# Mediterranean Diet Prevents Alzheimer’s-Related Cardiac Dysfunction by Modulating Heart Lipid Metabolism in a Sex-Specific Manner

**DOI:** 10.64898/2026.12.03.770849

**Authors:** Mariana Acquarone, Bruna Visniauskas, Pragney Deme, Ana Paula de Oliveira Leite, Alejandra N. Martinez, Allan K.N. Alencar, Fabiola Diniz, Giovane G. Tortelote, Sarah H. Lindsey, Gregory Bix, Norman J. Haughey, Demetrius Maraganore

## Abstract

**BACKGROUND:** Alzheimer’s disease (AD) is increasingly associated with cardiovascular dysfunction, with shared mechanisms involving metabolic dysregulation and mitochondrial impairment. Subclinical myocardial dysfunction may develop before detectable changes in conventional cardiac parameters. Although the Mediterranean diet (MeDi) has recognized cardiovascular and neuroprotective benefits, its effects on early cardiac dysfunction and underlying metabolic pathways in AD remain poorly understood.

**METHODS:** Males and females 5XFAD transgenic AD mice fed either a control diet (CD) or a MeDi for 24 weeks, were evaluated for cardiac function and structure via speckle-tracking echocardiography, systolic blood pressure, body composition via dual-energy X-ray absorptiometry and spontaneous locomotion. Molecular changes were evaluated by proteomics, metabolomics, and lipidomics. Mitochondrial copy number was quantified, and sarcomeric integrity, mitochondrial morphology, and cytosolic autophagic flux were determined by transmission electron microscopy.

**RESULTS:** CD-fed 5XFAD mice exhibited increased global longitudinal and reduced radial longitudinal strain despite preserved ejection fraction. MeDi improved myocardial strain in both sexes. In males, MeDi also reduced systolic blood pressure, prevented the increase in left ventricular mass, and increased locomotor activity. Proteomics revealed enrichment of fatty acid oxidation-related pathways in both sexes, with more extensive mitochondrial and sarcomeric protein changes in males and lipid and lipoprotein-associated changes in females. MeDi increased cardiac tricarboxylic acid cycle intermediates and ATP levels and altered lipid remodeling pathways in both sexes. mtDNA copy number increased in males and was restored in female 5XFAD mice. Electron microscopy showed severe myofibrillar and mitochondrial disruption in CD-fed males, which was absent following MeDi consumption, whereas female hearts maintained myofibrillar integrity across diets.

**CONCLUSIONS:** Long-term MeDi consumption improved subclinical myocardial function in male and female 5XFAD mice, accompanied by shared metabolic changes and distinct sex-related cardiac adaptations. These findings establish long-term MeDi intervention as a viable translational strategy to prevent cardiometabolic dysfunction and protect cardiovascular health in AD.

**Novelty and Significance:** *What Is New?:*

- This study provides evidence based on the preventive potential of long-term MeDi consumption in improving subclinical myocardial dysfunction in male and female 5XFAD mice despite preserved ejection fraction.
- MeDi prevents severe myofibrillar damage in male 5XFAD mice, accompanied by changes in mitochondrial organization and cardiac structural proteins, while females maintain myofibrillar integrity regardless of diet.
- Integrated proteomic, metabolomic, and lipidomic analyses reveal the direct impact of MeDi in changing cardiac energy and lipid metabolism, with distinct molecular responses between males and females.

*What are the clinical implications?:*

- MeDi preserves myocardial structural and function in experimental AD, providing a preclinical rationale for investigating its cardioprotective effects in individuals with AD.
- Global longitudinal strain enables early detection of subclinical myocardial dysfunction and may help monitor cardiac changes in response to diet, supporting its integration into clinical practice.
- Understanding the sex-specific mechanisms underlying the protective effects of MeDi may inform dietary personalized approaches and identify new therapeutic strategies for AD and CVD.

## INTRODUCTION

Cardiovascular disease (CVD) is increasingly recognized as an important contributor to Alzheimer’s disease (AD) progression^[1]^. AD is a neurological disorder characterized by the progressive accumulation of extracellular β-amyloid (Aβ) plaques, intracellular neurofibrillary tangles composed of hyperphosphorylated tau, and chronic neuroinflammation. Growing evidence suggests a bidirectional relationship between CVD and AD through neurovascular and systemic pathways, collectively known as the heart–brain axis^[2]^. CVD risk factors and subclinical myocardial dysfunction may accelerate cerebrovascular injury and neurodegeneration, while AD-related mechanisms may also impair cardiac health^[3]^. Both conditions share risk factors, including obesity, hyperlipidemia, diabetes, and aging, and common mechanisms such as chronic inflammation, oxidative stress, endothelial dysfunction, and mitochondrial impairment. Sex also influences the risk and progression of both diseases. However, the mechanisms linking CVD and AD remain poorly understood, and specific therapies targeting both cardiovascular and neurodegenerative dysfunction are lacking.

Accumulating evidence indicates that subclinical changes in cardiac structure and function in the general population are associated with an increased risk of adverse neurological outcomes. Clinical studies have shown that patients with AD are more likely to exhibit structural and functional cardiac abnormalities, including heart failure^[4]^, impaired diastolic function^[5, 6]^, increased left ventricle (LV) wall thickness, abnormal LV motion ^[7, 8]^, and reduced ejection fraction (EF)^[9–12]^. However, conventional measures of LV systolic function, such as EF and fractional shortening (FS), may fail to detect early myocardial dysfunction because they primarily reflect ventricular cavity emptying rather than myocardial deformation. Speckle-tracking echocardiography provides a more sensitive assessment of myocardial mechanics through strain analysis. Global longitudinal strain (GLS) reflects longitudinal myocardial shortening and is particularly sensitive to changes in subendocardial fiber function, which is vulnerable to metabolic, microvascular, and inflammatory injury^[13]^. Therefore, GLS may identify subclinical myocardial dysfunction before conventional systolic parameters become abnormal ^[14]^.

Cardiac contractile function depends on continuous ATP production, supported primarily by mitochondrial oxidative metabolism and the utilization of different energy substrates, particularly fatty acids and glucose. Alterations in mitochondrial function and substrate metabolism can impair cardiac energy homeostasis and contribute to myocardial dysfunction. Importantly, mitochondrial abnormalities and metabolic dysregulation have been implicated in both CVD and AD^[15–19]^, suggesting that disturbances in cellular energy metabolism may represent a shared mechanism linking these conditions. Changes in lipid metabolism and mitochondrial homeostasis may also influence cardiac structural integrity and contractile function. However, whether AD-related pathology is associated with early alterations in cardiac energy metabolism and whether these responses differ between males and females remain poorly understood.

Lifestyle interventions, including exercise and diet, represent promising low-cost and low-risk strategies to improve cardiovascular and brain health. Among these, the Mediterranean diet (MeDi), characterized by a high consumption of plant-based foods, whole grains, unsaturated fats, and polyphenols, is associated with cardiovascular and neuroprotective benefits, including improved cognitive function^[20, 21]^, reduced risk of AD^[22–25]^ and CVD^[26–28]^, and lower risk of heart failure, particularly in women^[29]^.

Clinical and preclinical studies have shown that metabolic dysfunction plays an essential role in the development and progression of chronic diseases, including metabolic disorders^[15]^, CVD^[16, 17]^, and AD^[18, 19]^. Importantly, metabolic dysfunction can be influenced by diet interventions ^[30, 31]^, including MeDi and some of its isolated components^[32–34]^. Dietary interventions can also influence mitochondrial and metabolic pathways^[27–31]^, potentially affecting cardiac energy metabolism and function. However, the effects of long-term MeDi consumption on subclinical myocardial dysfunction and cardiac molecular adaptations in AD remain unclear. Therefore, this study investigated whether long-term MeDi consumption preserves cardiac function and modulates metabolic and mitochondrial pathways in the 5XFAD mouse model of AD, considering sex as a biological variable.

## METHODS

### Data availability

The detailed Materials and Methods section is in the Supplemental Materials. Data from this study are available from the corresponding author upon request.

### Animals and experimental design

Male and female 5XFAD transgenic mice (MMRRC Strain #034840-JAX) and C57BL/6J wild-type mice (Strain #000664) were obtained from The Jackson Laboratory (Bar Harbor, ME, USA) and acclimated for one week before the study began. Mice were housed in sterile cages in a climate-controlled facility under a 12-hour light/dark cycle, with ad libitum access to food and water. At 12 weeks of age, animals were randomly assigned using an Excel random number generator (Microsoft) to one of two dietary groups: control diet (CD; 16.7% protein, 53.8% carbohydrate, 6.8% fat; Research Diets #D12052705C) or Mediterranean diet (MeDi; 13.2% protein, 48.7% carbohydrate, 20.5% fat; Research Diets #D12052702D). The MeDi was formulated based on the Food and Agriculture Organization’s Food Balance Sheets for Greece in 1961, while the CD was designed as a standard laboratory rodent diet. The composition of both diets is summarized in Supplementary Table 1. The diets differed in both macronutrient composition and ingredient sources, with olive oil serving as the primary fat source in the MeDi and a mixture of fats typically used for rodents in the CD.

As illustrated in Figure 1A, mice were fed their respective diets for 24 weeks, starting at 12 weeks of age. Body weight and food consumption were recorded weekly throughout the dietary intervention. After 24 weeks, mice underwent blood pressure measurements, dual-energy X-ray absorptiometry (DEXA), echocardiography, and assessment of locomotor activity. At 38 weeks of age, mice were euthanized by decapitation for tissue collection. The heart, brain, liver, kidneys, and uterus were collected and weighed. Organ weights were normalized to tibia length to minimize the influence of diet-induced changes in body mass. All procedures were approved by the Tulane University Institutional Animal Care and Use Committee (IACUC) and conducted in accordance with NIH guidelines for animal research.

**Figure 1.**
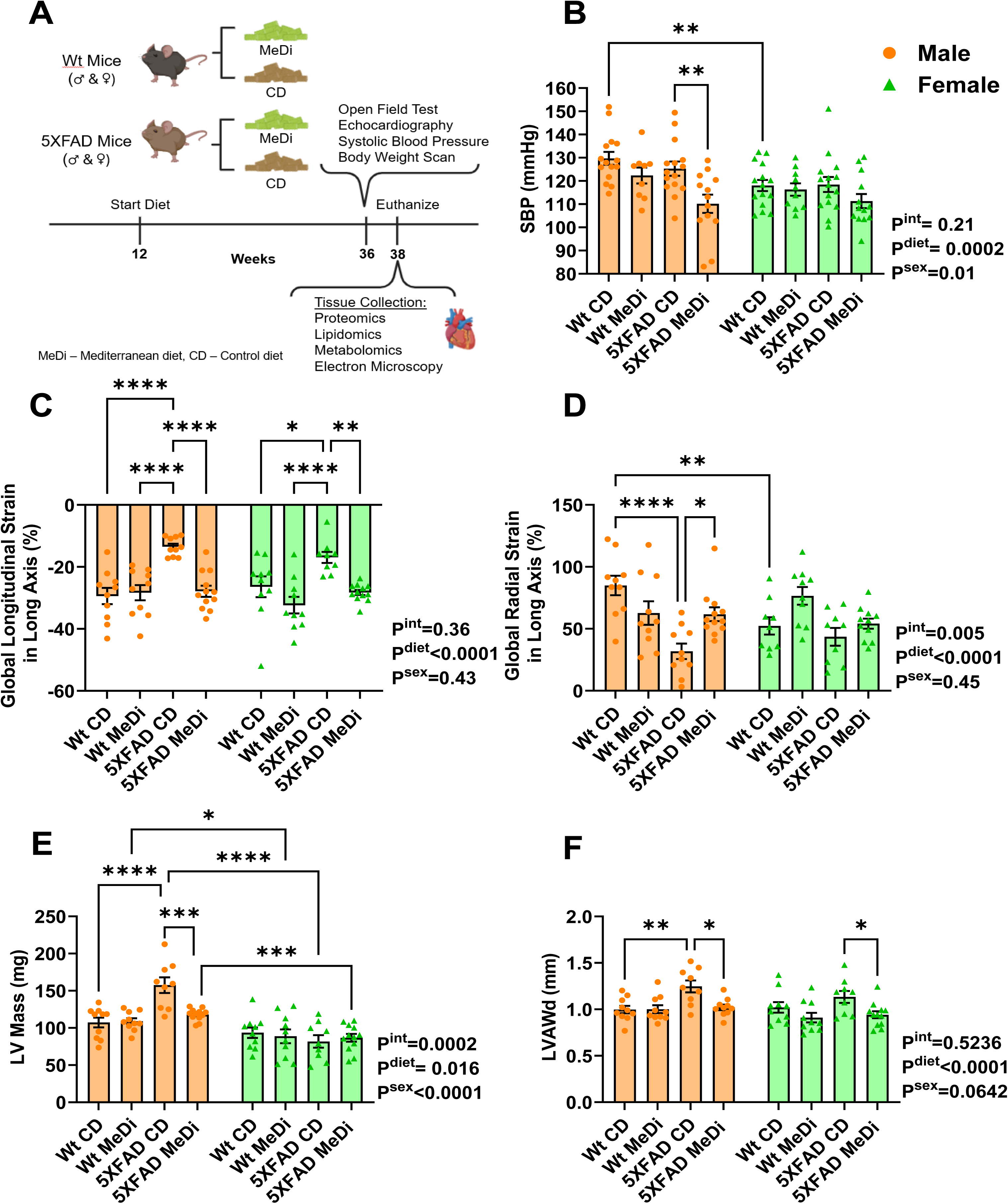
Mediterranean diet (MeDi) improves cardiac function and modulates systolic blood pressure in 5XFAD mice. (A) Experimental design. Male and female wild-type (Wt) and 5XFAD mice received a control diet (CD) or MeDi for 24 weeks, followed by physiological assessments and heart collection. (B) Significant effects of sex and diet on systolic blood pressure (SBP), with MeDi reducing SBP in male 5XFAD mice. (C) MeDi improved global longitudinal strain in both sexes. (D) MeDi improved global radial strain in male 5XFAD mice. (E) MeDi attenuated increased left ventricular (LV) mass in male 5XFAD mice, with significant sex and diet effects. (F) MeDi reduced LV anterior wall thickness at end-diastole (LVAWd) in both sexes. Data are mean ± SEM. Two-way ANOVA followed by Tukey’s multiple comparisons test. *P<0.05, **P<0.01, ***P<0.001, ****P<0.0001.

### Strain imaging and echocardiography

Cardiac function was assessed using the Vevo F2 Imaging System (FUJIFILM Visual Sonics, Toronto, ON, Canada) equipped with a 20 MHz ultra-high-frequency linear-array transducer. Anesthesia was induced with 5% isoflurane and maintained at 1.5–3% via nose cone, with mice positioned supine on a heated platform at 37°C. To detect subclinical cardiac dysfunction, parasternal long-axis B-mode images were acquired for speckle-tracking echocardiographic analysis of global longitudinal and radial strain. Short- and long-axis B-mode parasternal views of both ventricles were obtained to assess the convention LV systolic indicators, including LV ejection fraction, fractional shortening, and cardiac output by using Simpson’s method^[35]^. In addition, parasternal short-axis M-mode images at the mid-papillary level were obtained to measure LV wall thickness and chamber dimensions.

### Systolic blood pressure by tail-cuff plethysmography

Systolic blood pressure (SBP) was recorded using the Visitech BP2000 system (Visitech Systems, Inc.). Mice were placed in holders on a heated platform (37°C) and allowed to acclimate for 5 minutes. Following the initial 5 blood pressure measurements, 20 additional measurements were taken. This process was repeated daily for 5 consecutive days. All blood pressure measurements were conducted at the same time each day to account for the effects of the circadian rhythms on blood pressure. Daily averages were calculated, and the final SBP was reported as the mean of the daily averages, excluding any days with values exceeding ± 2 standard deviations.

### Dual-energy X-ray absorptiometry (DXA)

Body composition was assessed using a Dual-Energy X-ray Absorptiometry Body Composition Analyzer (DXA, InAlyzer2, model S, Micro Photonics Inc., Allentown, PA, USA), calibrated with a reference phantom according to the manufacturer’s instructions. Animals were anesthetized with isoflurane (5% induction, 0.75-1.5% maintenance), and bone mineral density and composition of soft tissue (% lean and % fat) measurements were acquired. Scans were performed using the mouse sample type and optimum mode setting (scanning time: 84 s). The device uses dual-energy X-ray beams (80 kV/1.2 mA and 55 kV/0.7 mA) in a fan beam configuration to provide *in vivo* precision with <5% coefficient of variation (CV) and <1% standard deviation (SD). The scan area was 5.5 × 8.27 inches, with an image pixel pitch of 99 × 99 μm. Body mass, fat, and lean mass were recorded in grams and as a percentage of total mass.

### Locomotor activity

Locomotor activity and exploratory behavior were assessed using an open-field test. Mice were placed in the center of a transparent acrylic arena (16 × 16 × 16 inches) and allowed to move freely for 5 minutes. Total distance traveled (cm) and average velocity (cm/s) were measured during the testing period. The arena was thoroughly cleaned with water between trials.

### Proteomics

After 24 weeks on the diets, hearts were collected, and left ventricles (LVs) were dissected for total protein extraction. LV samples from male and female 5XFAD mice fed a control diet (CD) or Mediterranean diet (MeDi) were processed at the Proteomics Core Facility at Tulane University School of Medicine (n = 5 per group). Proteins were extracted using RIPA buffer, normalized, alkylated, digested overnight, and prepared for liquid chromatography–tandem mass spectrometry (LC-MS/MS). Samples were analyzed using a Thermo Fisher Orbitrap Eclipse Tribrid mass spectrometer coupled to a Vanquish Neo LC system. Protein identification and quantification were performed using Spectronaut 20.3 (Biognosys) against the reviewed Mus musculus Swiss-Prot database. Differential protein abundance was assessed using statistical significance and fold-change thresholds.

### Metabolomics and lipidomics

Lipids and polar metabolites were extracted from LVs homogenates using a modified Matyash extraction method to generate separate lipid-rich (upper organic) and metabolite-rich (lower aqueous) fractions for downstream lipidomic and metabolomic analyses (n = 5 per group)^[36]^. The upper organic layer and lower aqueous layer were collected separately and stored at −20°C until analysis.

### Mitochondrial DNA copy number quantification

Total DNA was extracted from snap-frozen left ventricular (LV) tissue according to the manufacturer’s protocol. Mitochondrial DNA (mtDNA) copy number was quantified using the Mouse Mitochondrial DNA Copy Number Quantification qPCR Assay Kit (M8938, ScienCell), following the manufacturer’s instructions. All samples were analyzed in duplicate.

### Transmission electron microscopy

Left ventricular myocardial ultrastructure was evaluated by transmission electron microscopy (TEM). Briefly, mice were anesthetized and transcardially perfused with 30 mL of cold phosphate-buffered saline (PBS), followed by 60 mL of 2.5% glutaraldehyde and 2% paraformaldehyde in PBS (pH 7.4). Hearts were immediately excised, and LV tissue was dissected into approximately 2 mm sections and immersed in 4% glutaraldehyde and 2% paraformaldehyde in 0.1 M cacodylate buffer (pH 7.4) for 24 hours. After washing with 0.1 M cacodylate buffer, samples were post-fixed with 2% osmium tetroxide, dehydrated through a graded acetone series, and embedded in Epon resin. Ultrathin sections (90 nm) were prepared, stained with 2% uranyl acetate and Reynolds lead citrate, and examined using a JEOL JEM-1400 transmission electron microscope equipped with a Gatan digital camera.

### Statistical analysis

Sample sizes were determined from an a priori power analysis performed in G*Power Software (Heinrich-Heine-Universität, Dusseldorf, Germany). Graphs and statistical analyses were performed using GraphPad Prism Software v.11 (GraphPad San Diego, CA). Data are presented as mean ± SEM. Differences between groups were analyzed using two-way ANOVA followed by Turkey post hoc test. Main effects of sex and diet, as well as their interaction, were evaluated. A P value < 0.05 was considered statistically significant. Graph colors were selected from the colorblind-friendly Okabe–Ito palette, and groups were distinguished by marker shape (male: ●; female: ▴) to ensure accessibility and readability in grayscale. All omics data were log2 transformed. Differential abundance was assessed using two-tailed, unpaired Welch’s t-tests assuming unequal variances. Log2 fold changes (log2FC) were calculated as differences in mean log2 abundances between comparison groups. Features were considered significantly altered when the raw Welch p-value was <0.05 and |log2FC| >0.25. The effects of sex, diet, and their interaction were further evaluated using a 2 × 2 factorial linear model followed by sequential (Type I) ANOVA. Statistical testing, PCA, factorial ANOVA, and multiple-testing correction were performed using functions from the R stats package.

## RESULTS

### MeDi improves cardiac function and attenuates LV remodeling in 5XFAD mice

Systolic blood pressure (SBP) was significantly reduced in MeDi-fed male 5XFAD mice compared with CD-fed counterparts (Figure 1B). Two-way ANOVA revealed significant effects of diet (P = 0.0002) and sex (P = 0.01), indicating that SBP differed between males and females and was influenced by dietary intervention. Male and female 5XFAD mice fed CD exhibited impaired global longitudinal strain (GLS) and radial strain compared with Wt controls, despite preserved conventional indices of systolic and diastolic function (Supplementary Table 2). MeDi improved GLS in both sexes (Figure 1C), with a significant diet effect (P < 0.0001) but no significant sex × diet interaction (P = 0.36), suggesting a similar dietary response between males and females. In contrast, radial strain showed a significant sex × diet interaction (P = 0.005), with MeDi improving radial strain in both sexes but producing different response patterns between males and females (Figure 1D). Cardiac structural assessment revealed a marked increase in LV mass in CD-fed male 5XFAD mice compared with Wt controls, which was prevented by MeDi (Figure 1E). This response was associated with significant effects of sex (P < 0.0001), diet (P = 0.016), and their interaction (P = 0.0002), indicating a sex-dependent pattern of LV remodeling. In contrast, LV mass remained comparable across female groups, regardless of genotype or diet. Diastolic LV anterior wall thickness (LVAWd) was also increased in CD-fed 5XFAD mice and reduced by MeDi in both sexes (Figure 1F), with a significant diet effect (P < 0.0001) but no significant sex × diet interaction (P = 0.5236). Overall, MeDi improved subclinical cardiac function in both sexes, while its effects on LV mass and blood pressure were more evident in male 5XFAD mice.

### Sex-dependent effects of MeDi on body composition, energy intake, and locomotor activity

After 24 weeks of dietary intervention, male and female Wt mice fed a MeDi had higher body weights than those fed a CD, but not in 5XFAD mice (Figure 2A). Body weight was higher in males than females (P < 0.0001), with a significant sex × diet interaction (P = 0.0074), indicating differences in body weight responses to MeDi between sexes. Daily caloric intake increased with MeDi in Wt mice of both sexes and female 5XFAD mice (P < 0.0001 for the overall diet effect), whereas no significant difference was observed between CD- and MeDi-fed male 5XFAD mice (Figure 2B). Caloric intake also differed by sex (P < 0.0001), with a significant sex × diet interaction (P = 0.004). MeDi significantly increased fat mass percentage in Wt mice of both sexes and female 5XFAD mice, but not in male 5XFAD mice (Figure 2C). These changes were accompanied by a reduction in lean mass percentage in the same groups (Figure 2D). Both fat and lean mass percentages were influenced by diet and sex (P < 0.0001 for both factors). No significant differences in bone mineral density were observed among groups (Supplementary Table 2). Heart weight normalized to tibia length (HW/TL) was significantly increased in MeDi-fed male 5XFAD mice compared with CD-fed counterparts, whereas no significant dietary changes were observed in females (Figure 2E). In contrast, female 5XFAD mice had lower HW/TL than Wt females regardless of diet. The significant sex × diet interaction (P < 0.0001) further indicated differences in cardiac mass responses between males and females. No significant differences in the weights of other organs were observed. MeDi significantly increased spontaneous locomotor activity in male 5XFAD mice, as demonstrated by a greater total distance traveled in the open-field test (Figure 2F). This improvement was not observed in females, whose locomotor activity remained relatively unchanged across diets, suggesting that the beneficial effect of MeDi on locomotor activity was more pronounced in males (sex × diet interaction, P = 0.0001).

**Figure 2.**
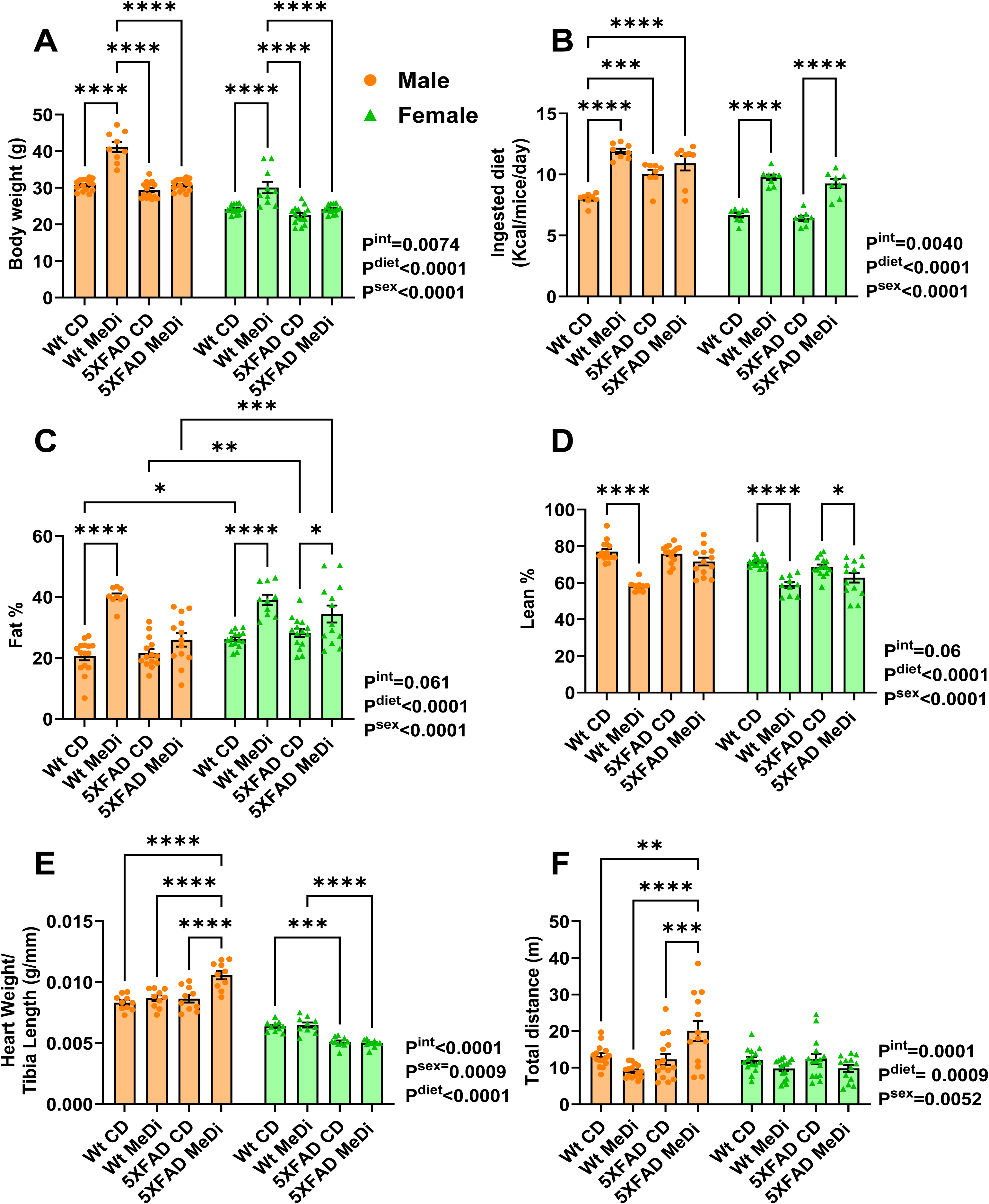
Mediterranean diet (MeDi) alters body composition, heart weight, and locomotor activity in male and female 5XFAD mice. (A) MeDi increased body weight in wild-type (Wt) mice of both sexes, with no significant effect in 5XFAD mice. (B) MeDi increased daily caloric intake in Wt males and females and 5XFAD females. (C) MeDi increased body fat percentage in Wt mice of both sexes and 5XFAD females. (D) MeDi reduced lean mass percentage in Wt mice of both sexes and 5XFAD females. (E) MeDi increased heart weight normalized to tibia length in male 5XFAD mice, whereas female 5XFAD mice exhibited reduced heart weight regardless of diet. (F) MeDi increased total distance traveled during the 5-minute open-field test in male 5XFAD mice. Significant effects of sex, diet, and their interaction are indicated in each panel. Data are mean ± SEM (n=15/group). Two-way ANOVA followed by Tukey’s multiple comparisons. *P<0.05, **P<0.01, ***P<0.001, ****P<0.0001.

### MeDi promotes sex-specific cardiac proteomic remodeling and lipid metabolism in 5XFAD mice

To investigate the molecular mechanisms underlying the cardioprotective effects of MeDi and the observed sex differences, we performed proteomic profiling of left ventricular tissue from male and female 5XFAD mice. Among approximately 3,870 identified proteins, MeDi altered the abundance of 200 proteins in males (139 upregulated and 61 downregulated; Figure 3A), compared with 66 proteins in females (31 upregulated and 35 downregulated; Figure 3B). Pathway enrichment analysis revealed enrichment of lipid metabolic processes in both sexes, particularly fatty acid β-oxidation, fatty acid catabolism, and lipid oxidation. In males, MeDi also increased the abundance of proteins associated with mitochondrial organization, respiratory chain complex assembly, and cytochrome c oxidase assembly, while proteins involved in glycolysis and glucose catabolism were reduced (Figure 3A). In contrast, female 5XFAD hearts exhibited fewer proteomic changes, with mitochondrial gene expression identified among the pathways associated with downregulated proteins (Figure 3B).

**Figure 3:**
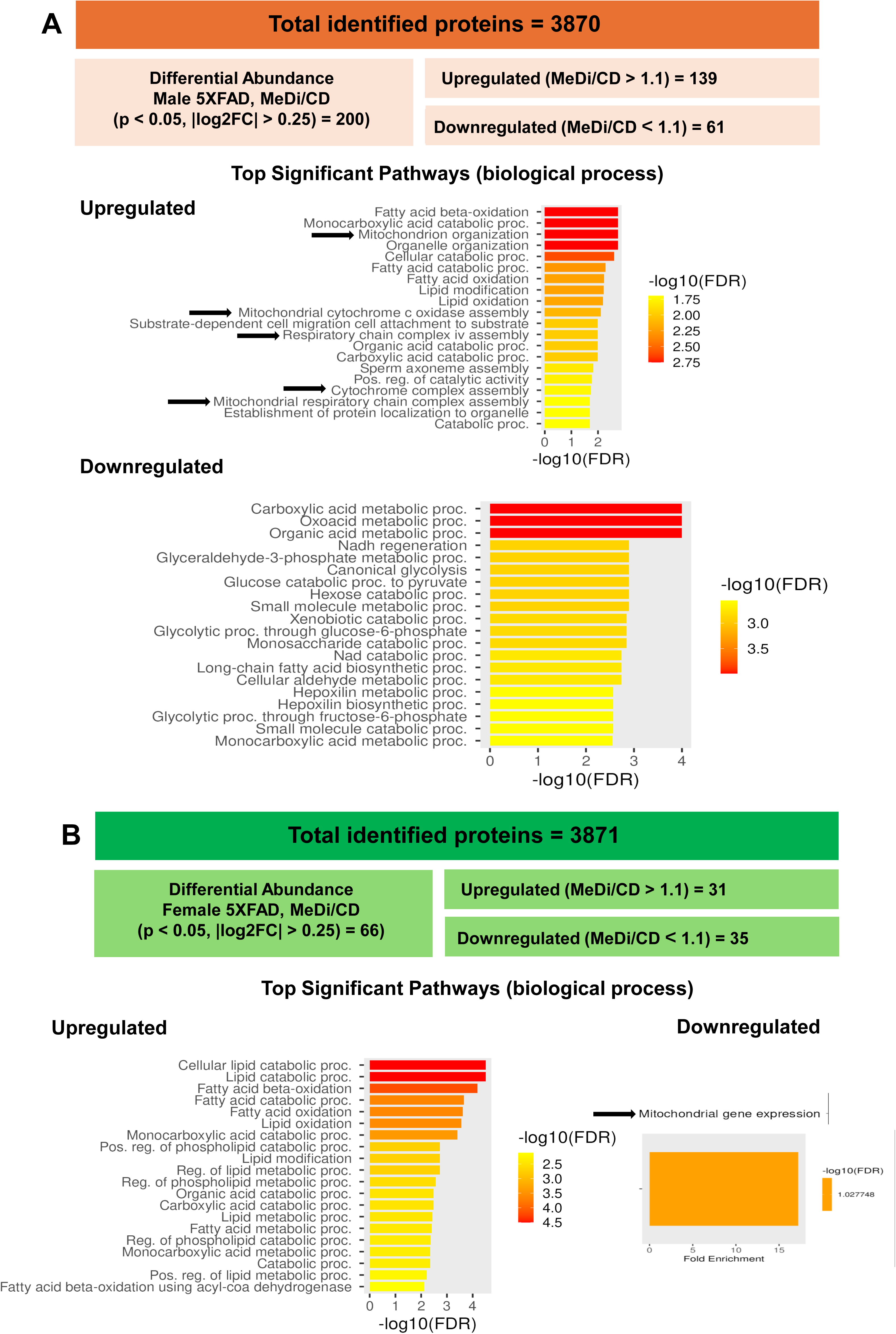
MeDi promotes a shift toward oxidative cardiac metabolism in male and female 5xFAD mice. Total identified proteins and filtering parameters used final up- and downregulated protein list per experimental condition (P < 0.05, |log2FC| > 0.25). Differentially abundant proteins were used as input for enrichment analysis. Bar graphs show top-significant pathways impacted after 6 months of MeDi on 5XFAD male and female mice (*n*= 5 mice per group). Top terms were ordered by log10(p-value) obtained from the enrichment analysis with EnrichR. Mitochondrial-related terms are highlighted by black arrows. (**A**) Proteomic pathway enrichment analysis of differentially abundant proteins in male 5xFAD mice fed a MeDi showed that upregulated biological processes were predominantly associated with mitochondrial organization, fatty acid β-oxidation, lipid catabolism, respiratory chain complex assembly, and oxidative metabolism, whereas downregulated pathways were enriched for glycolysis, glucose metabolism, NADH regeneration, and carbohydrate catabolic processes. (**B**) Proteomic pathway enrichment analysis of differentially abundant proteins in female 5xFAD mice fed MeDi showed that upregulated pathways were enriched for fatty acid β-oxidation, lipid metabolism, phospholipid metabolism, and fatty acid catabolism, whereas mitochondrial gene expression was the only significantly downregulated biological process.

### MeDi promotes sex-specific mitochondrial proteomic remodeling and increases cardiac mtDNA copy number in 5XFAD mice

To further investigate sex differences in cardiac mitochondrial responses to MeDi, we compared mitochondrial-related proteins in male and female 5XFAD mice. Only 16 differentially abundant proteins (6.4%) were shared between sexes (Figure 4A), of which four were identified as mitochondrial proteins using the MitoCarta 3.0 database. Overall, males exhibited more extensive changes in mitochondrial protein abundance than females (33 vs. 10 proteins; Figure 4B). MeDi significantly increased mtDNA copy number in Wt and 5XFAD males compared with their respective CD-fed controls (Figure 4C). In contrast, female 5XFAD mice fed CD exhibited reduced mtDNA copy number compared with Wt females, which was restored by MeDi. No significant dietary effect was observed in Wt females, indicating distinct responses between sexes (sex × diet interaction, P = 0.01). Pathway enrichment analysis further revealed differences in mitochondrial-related processes between males and females (Figure 4D). In males, MeDi-associated proteins were enriched in mitochondrial organization, protein targeting to mitochondria, and respiratory chain complex assembly. In females, enriched pathways were primarily related to lipid metabolism, including regulation of fatty acid oxidation and fatty acid catabolism, as well as mitochondrial gene expression.

**Figure 4:**
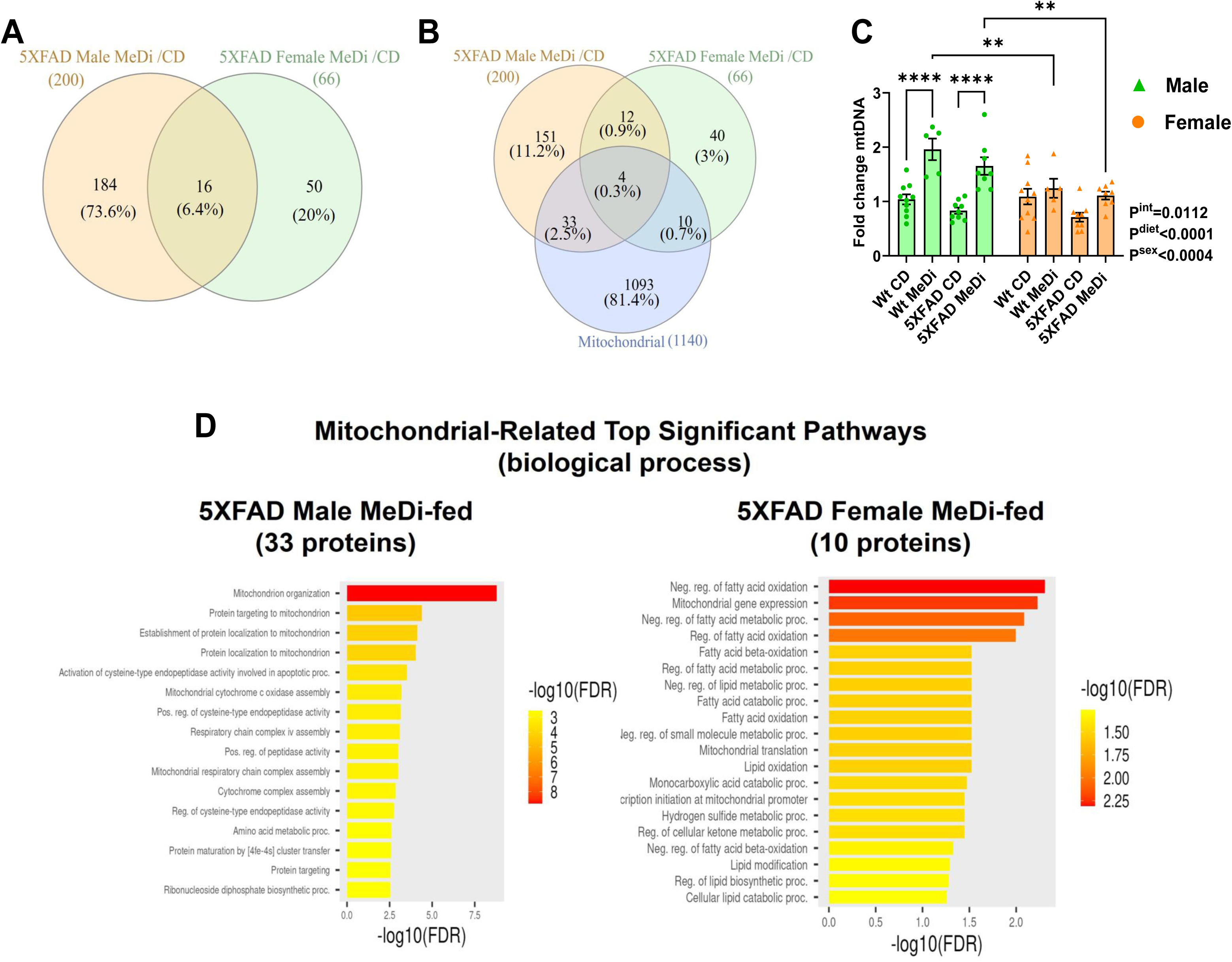
MeDi modulates mitochondrial structure and function in the hearts of male and female 5XFAD mice. (**A**) Venn diagram showing the overlap of differentially abundant proteins identified in male and female 5xFAD mice fed a MeDi compared with the CD. (**B**) Overlap between differentially abundant proteins and the MitoCarta3.0 mitochondrial protein database. (**C**) Relative mitochondrial DNA (mtDNA) copy number in Wt and 5XFAD mice fed either a CD or MeDi. MeDi increased mtDNA copy number in male mice regardless of genotype and restored the reduced mtDNA copy number observed in female 5XFAD mice fed a CD. Data are plotted as means ± SE and analyzed using two-way ANOVA. *p < 0.05, **p < 0.01, ***p < 0.001 as indicated (n= 5-10/group). (**D**) Biological process enrichment analysis of differentially abundant mitochondrial-related proteins. In males, MeDi predominantly enriched pathways related to mitochondrial organization, protein targeting to mitochondria, respiratory chain complex assembly, and cytochrome c oxidase assembly. In females, enriched pathways were primarily associated with fatty acid β-oxidation, lipid metabolism, mitochondrial gene expression, and mitochondrial translation.

### MeDi induces similar cardiac metabolic changes in both males and females 5XFAD mice

To determine whether the proteomic changes were accompanied by alterations in cardiac metabolism, we performed metabolomic profiling of left ventricular tissue. Among the top 50 metabolites analyzed, male and female 5XFAD mice exhibited similar moderate pattern of changes in response to MeDi (Figure 5). In male 5XFAD mice, 67 metabolite features were significantly altered following MeDi intervention compared with CD, including 34 increased and 33 decreased features (Supplementary Figure S2A). In females, 40 metabolite features were significantly altered, comprising 19 increased and 21 decreased features (Supplementary Figure S2B). Overall, males exhibited a greater number of MeDi-responsive metabolites (Figure 5) and proteins (Figure 3) than females, suggesting differences in the magnitude and pattern of cardiac metabolic remodeling between sexes, indicating that MeDi influences multiple interconnected metabolic processes in 5XFAD hearts.

**Figure 5.**
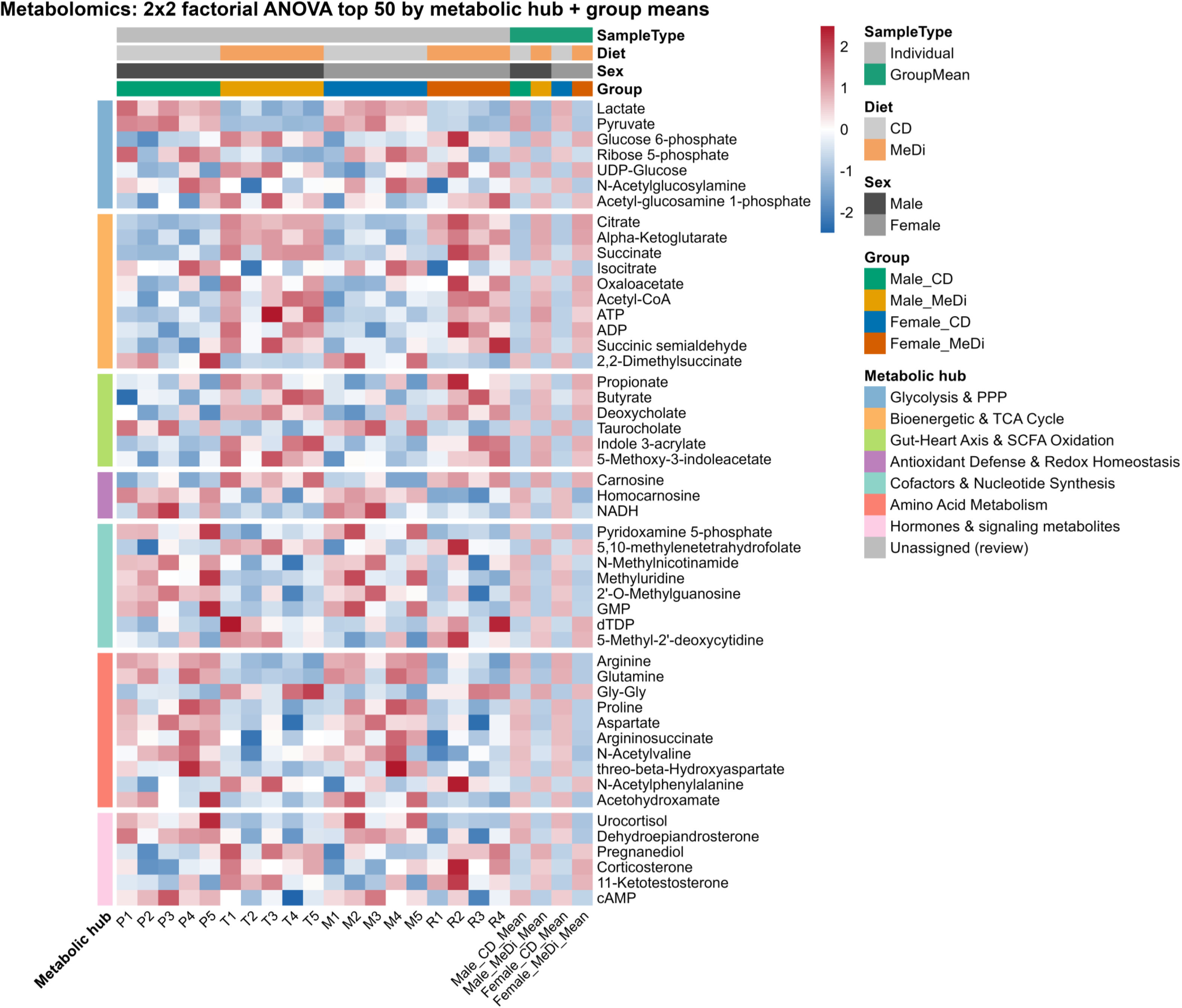
Functional classification of the top 50 cardiac metabolites identified by two-way factorial ANOVA in male and female 5XFAD mice receiving control or Mediterranean diet. The top 50 ANOVA-ranked metabolites were organized into seven functional metabolic hubs based on their known biochemical associations. The heatmap displays individual sample abundances and four experimental group means, represented as row-wise Z-scores. Red indicates higher and blue indicates lower relative abundance within each metabolite. Top annotation bars indicate sample type, dietary treatment, sex, and experimental group; the left annotation identifies metabolic functional categories. Metabolite order was determined by functional classification without hierarchical clustering. Group means are displayed for visualization only. Features were selected according to nominal ANOVA significance for at least one of the sex, diet, or sex × diet terms.

The top 50 ANOVA-ranked metabolites were organized into seven biologically relevant metabolic hubs: (1) glycolysis and the pentose phosphate pathway (PPP), (2) bioenergetics and the tricarboxylic acid (TCA) cycle, (3) gut–heart axis and short-chain fatty acid (SCFA) oxidation, (4) antioxidant defense and redox homeostasis, (5) cofactors and nucleotide synthesis, (6) amino acid metabolism, and (7) hormones and signaling metabolites (Figure 5). The heatmap revealed distinct abundance patterns across the four experimental groups, indicating substantial variation in cardiac metabolic profiles associated with diet and sex. Energy metabolism and TCA cycle intermediates exhibited particularly prominent differences between dietary groups. Several metabolites involved in mitochondrial energy metabolism, including citrate, α-ketoglutarate, isocitrate, oxaloacetate, acetyl-CoA, ATP, and ADP, generally showed higher relative abundances in MeDi-treated mice than in their corresponding CD groups in both sexes. In contrast, components of glycolysis and the PPP exhibited heterogeneous responses. Lactate and ribose 5-phosphate tended to show lower relative abundance following MeDi, whereas glucose 6-phosphate and selected glucose-derived metabolites showed higher relative abundance. These findings suggest dietary remodeling of central carbon metabolism and mitochondrial-associated energy pathways.

MeDi also increased cardiac levels of the gut microbiota-derived short-chain fatty acids (SCFAs) propionate and butyrate in both sexes. Changes in bile acid profiles included increased deoxycholate (DCA) and reduced taurocholate levels. In addition, MeDi increased metabolites associated with antioxidant defense and one-carbon metabolism, including carnosine and 5,10-methylenetetrahydrofolate. Cardiac levels of the steroid metabolites pregnanediol, 11-ketotestosterone, and corticosterone were also elevated following MeDi consumption. Changes in amino acid metabolism included lower relative abundances of arginine, glutamine, aspartate, proline, and N-acetylvaline in both male and female MeDi-treated 5XFAD mice than in their corresponding CD groups.

Collectively, these findings demonstrate that MeDi-associated cardiac metabolic remodeling in 5XFAD mice involves multiple interconnected biochemical pathways, particularly mitochondrial energy metabolism, glycolysis/PPP, amino acid metabolism, redox homeostasis, and nucleotide/cofactor metabolism. No statistically significant sex-specific differences in metabolite levels were observed following dietary intervention, suggesting comparable cardiac metabolic adaptation to AD-associated pathology in male and female mice (Supplementary Figure S2 C&D).

### MeDi induces sex-specific non-mitochondrial proteomic changes associated with lipid metabolism and cardiac structure in 5XFAD mice

To investigate non-mitochondrial mechanisms associated with cardiac responses to MeDi, we performed enrichment analysis of differentially abundant proteins after excluding mitochondrial-related proteins. In female 5XFAD hearts, 40 non-mitochondrial proteins were differentially abundant following MeDi consumption, with cellular component enrichment primarily associated with lipid and lipoprotein transport, including chylomicrons, low- and high-density lipoprotein particles, and triglyceride-rich plasma lipoprotein complexes (Figure 6A). In contrast, male 5XFAD hearts exhibited a broader response, with 151 differentially abundant non-mitochondrial proteins enriched in structural, extracellular, and cytoskeletal components, including the collagen-containing extracellular matrix, plasma membrane, caveolae, lysosomes, and sarcomeric structures such as the Z disc and I band (Figure 6B). Transmission electron microscopy revealed distinct differences in cardiac ultrastructure between sexes. Female 5XFAD mice maintained preserved myofibrillar organization and mitochondrial morphology under both diets (Figures 6C1 and 6C2). In contrast, CD-fed male 5XFAD mice exhibited severe myofibrillar disruption and cardiomyocyte necrosis (Figure 6C3), whereas MeDi-fed males showed preserved myofibrillar organization and the presence of cytosolic membrane structures consistent with autophagosomes and concentric membranous organelles, along with mitochondria exhibiting dilated cristae (Figure 6C4). Despite differences in the non-mitochondrial proteomic profiles between sexes, 12 proteins were shared between male and female 5XFAD hearts. Molecular function enrichment analysis of these shared proteins identified processes related to lipid metabolism and vitamin A processing, including β-carotene 15,15′-monooxygenase, retinyl-palmitate esterase, and palmitoyl-CoA oxidase activities (Figure 6D). Additional enriched functions included endoplasmic reticulum–autophagosome membrane tethering, cardiolipin and phosphatidylcholine binding, lysine acetyltransferase activity, and deacetylated histone binding.

**Figure 6:**
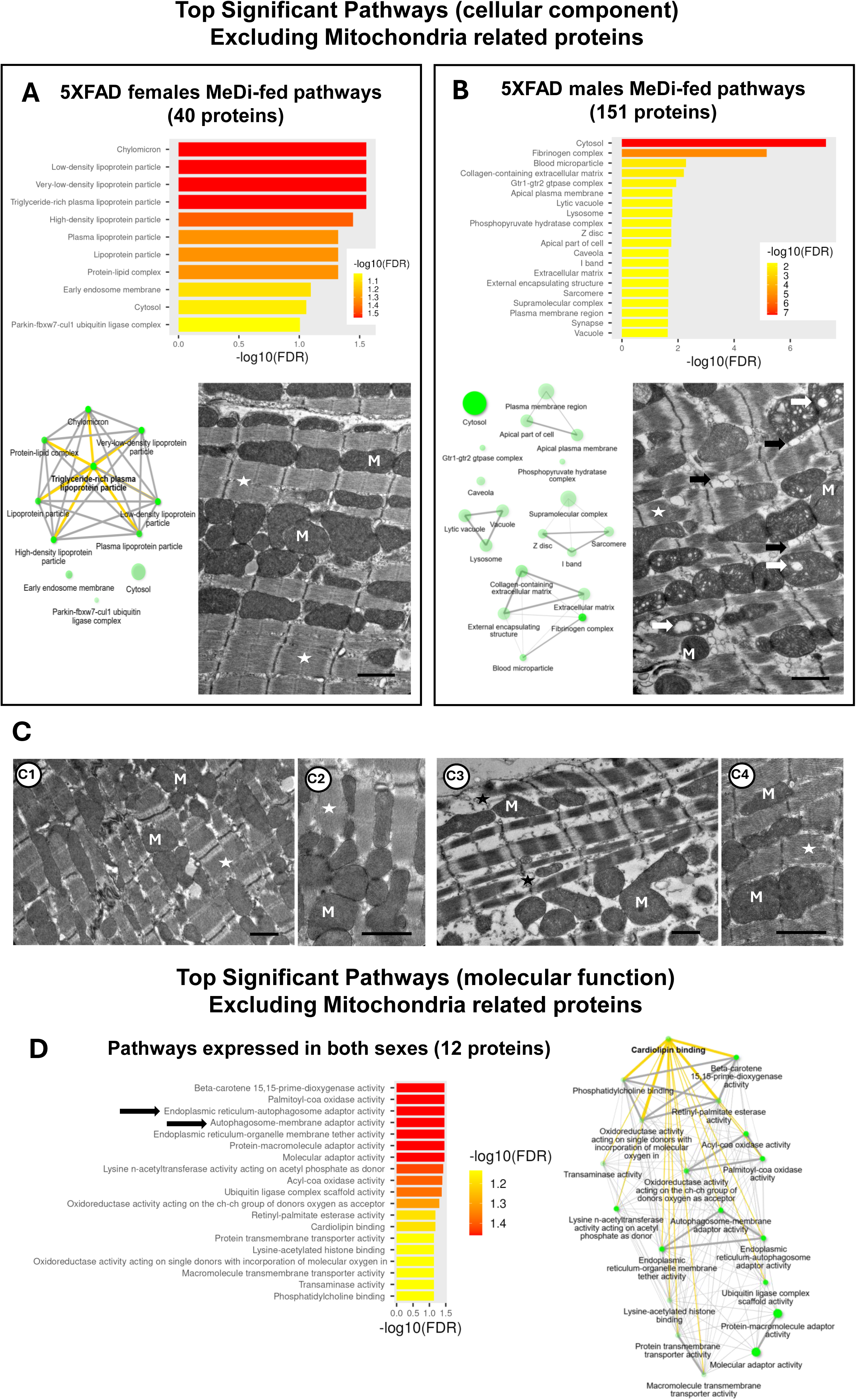
Sex-specific non-mitochondrial biological processes regulated by the MeDi in 5xFAD hearts. **(A)** Proteins uniquely regulated by MeDi in female 5xFAD mice after excluding mitochondria-related proteins showed enrichment in lipoprotein particles, including chylomicrons, very-low-density lipoproteins (VLDL), low-density lipoproteins (LDL), high-density lipoproteins (HDL), and plasma lipoprotein particles. Ultrastructural analysis showed a preserved organization of heart fibers and mitochondrial morphology. **(B)** Proteins uniquely regulated by MeDi in male 5xFAD mice after excluding mitochondria-related proteins showed enrichment in cytosol, extracellular matrix and sarcomeric components, in addition to lysosomal and plasma membrane-associated compartments. Ultrastructural analysis showed abundance in mitochondria with dilated cristae and intense formation of autophagy-related structures, including autophagosomes and concentric membrane structures in the cytosol. **(C)** 5XFAD female (C1) and Wt female (C2) and male (C4) fed a CD showed a preserved organization of heart fibers and mitochondrial morphology. 5XFAD male fed a CD (C3) showed a strong disorganization of heart fibers, despite the maintenance of classical mitochondrial morphology. **(D)** Proteins commonly regulated by MeDi in both male and female 5xFAD mice after excluding mitochondria-related proteins showed enrichment in oxidoreductase activity, phosphatidylcholine binding, acyl-CoA oxidase activity, endoplasmic reticulum-associated functions, protein transport, and ubiquitin ligase scaffold activity. Network plots shows the relationship between enriched pathways. Two pathways (nodes) are connected if they share 20% or more proteins. Darker nodes are more significantly enriched protein sets. Bigger nodes represent larger gene sets. Thicker edges represent more overlapped proteins. Preserved mitochondria (M), preserved cardiac fiber organization (white stars), mitochondria with dilated cristae (white arrows), autophagosomes (black arrows), damaged cardiac fiber organization (black star). Bars: 1 µm.

### Mediterranean diet–associated cardiac lipidomic remodeling

Lipidomics demonstrated the largest number of MeDi-associated molecular changes among the three omics approaches. In male 5XFAD mice, 445 lipid features were significantly altered relative to CD, including 142 increased and 303 decreased features **(Supplementary Figure S3A)**. In females, 464 lipid features were altered, comprising 198 increased and 266 decreased features. Thus, decreased lipid species predominated in both sexes, although individual lipid classes exhibited heterogeneous responses (**Supplementary Figure S3B**). To characterize sex- and MeDi-associated alterations in cardiac lipid metabolism, a 2 × 2 factorial ANOVA was performed across male and female 5XFAD mice receiving CD or MeDi. The top 50 ANOVA-ranked lipid species were organized according to their biochemical classes and biological functions, including mitochondrial membrane lipids, phospholipid and ether-lipid remodeling, glycerolipid turnover and storage, sphingolipid metabolism, sterol ester metabolism, and fatty acid handling (**Figure 7A**). The resulting heatmap revealed pronounced differences in lipid abundance patterns across the four experimental groups, with particularly prominent changes in cardiolipins, glycerophospholipids, and neutral glycerolipids. Mitochondrial membrane-associated lipids exhibited some of the most pronounced diet-related differences. Multiple cardiolipin (CL) species, including CL 70:7, CL 72:8, CL 74:8, CL 68:6, CL 74:3, and CL 74:11, generally displayed higher relative abundances in CD-fed mice and lower abundances in their MeDi-fed counterparts. A similar pattern was observed for monolysocardiolipin (MLCL 54:6) and dilysocardiolipin (DLCL 29:1). However, other cardiolipin species, including CL 76:10, CL 72:5, and CL 80:15, exhibited opposing patterns, with relatively higher abundances in MeDi groups. These observations indicate substantial remodeling of the cardiac cardiolipin molecular species profile rather than a uniform reduction in all mitochondrial membrane lipids. Given the essential structural role of cardiolipins in the mitochondrial inner membrane, these findings suggest that MeDi may influence mitochondrial membrane lipid composition in 5XFAD hearts. Glycerophospholipid and ether-linked phospholipid species demonstrated similarly prominent dietary responses. Several plasmalogen and ether phosphatidylethanolamine species, including PE P-38:2, PE P-34:2, PE O-34:3, PE P-36:3, and PE O-36:3, showed relatively higher abundances in CD-fed animals and lower abundances following MeDi.

**Figure 7.**
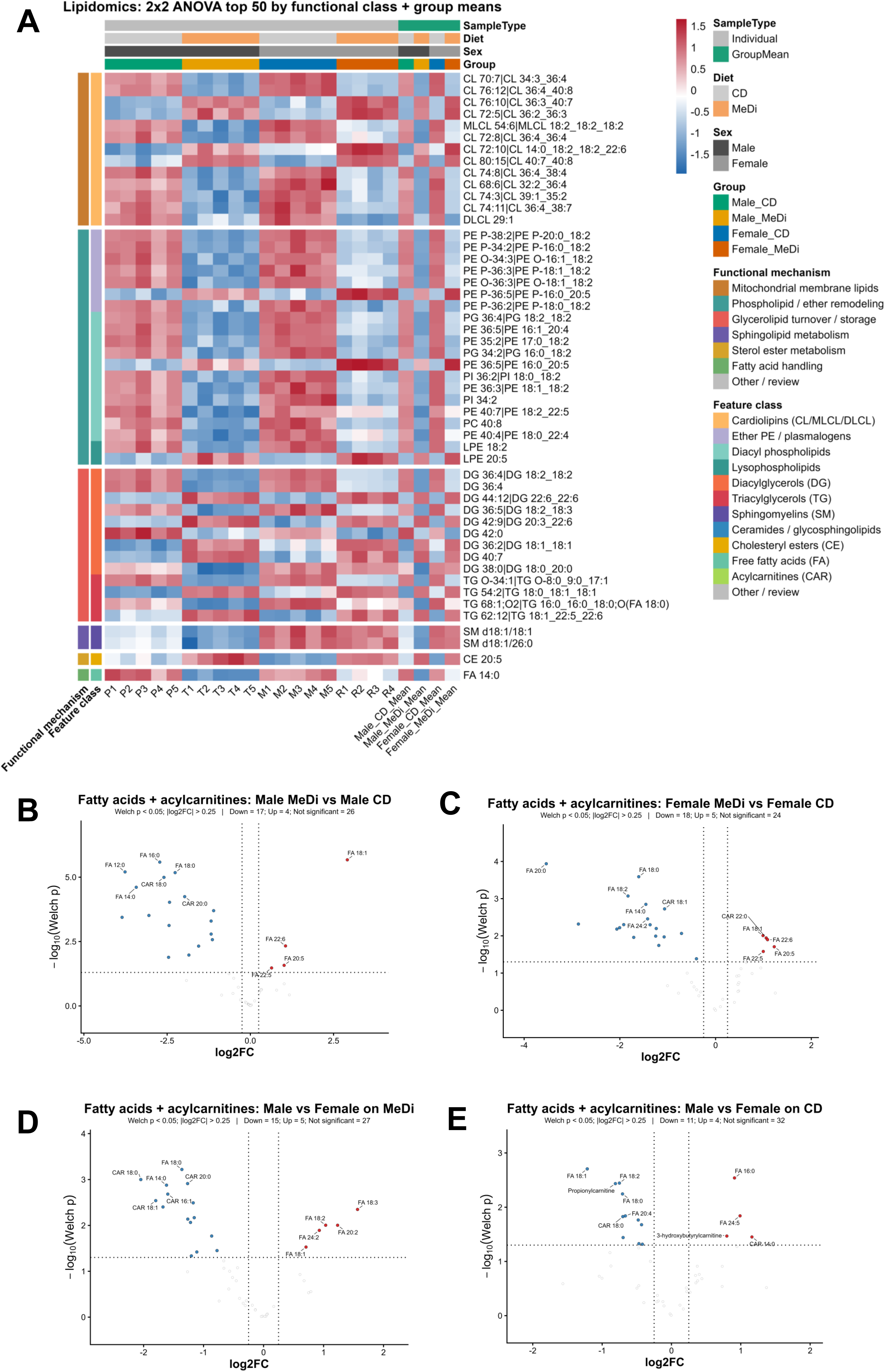
Mediterranean diet–associated remodeling of cardiac lipid species, fatty acids, and acylcarnitines in male and female 5XFAD mice. (A) Heatmap showing the top 50 lipid species identified by 2 × 2 factorial ANOVA across male and female 5XFAD mice receiving control diet (CD) or Mediterranean diet (MeDi). Lipid species were organized by biochemical class and biological function, including mitochondrial membrane lipids, phospholipid remodeling, glycerolipid metabolism, sphingolipid metabolism, and fatty acid handling. Individual sample abundances and corresponding group means are displayed as row-wise Z-scores, with red and blue indicating relatively higher and lower abundance, respectively. Annotation bars identify dietary treatment, sex, experimental group, lipid class, and functional mechanism. (B–E) Volcano plots showing differential abundance of 47 fatty acid and acylcarnitine features in (B) male MeDi versus male CD, (C) female MeDi versus female CD, (D) male versus female under MeDi, and (E) male versus female under CD. Significantly increased and decreased features are highlighted in red and blue, respectively, whereas nonsignificant features are shown in gray. Selected fatty acids and acylcarnitines are labeled. Together, these analyses highlight diet- and sex-associated remodeling of cardiac lipid composition and fatty acid metabolism in 5XFAD mice.

Comparable patterns were observed among selected diacyl phospholipids, including PG 36:4, PE 35:2, PI 36:2, PC 40:8, and PE 40:4. In contrast, selected phospholipid species, particularly PE P-36:5 and PE 36:5, showed relatively greater abundances under MeDi conditions. Notably, lysophosphatidylethanolamine species LPE 18:2 and LPE 20:5 also exhibited relatively higher abundances in MeDi-fed mice. Together, these observations suggest selective remodeling of membrane phospholipid and lysophospholipid composition, potentially reflecting changes in phospholipid turnover and fatty acyl-chain remodeling. Neutral glycerolipids showed heterogeneous responses across the experimental groups. Several diacylglycerol species, including DG 36:4, DG 36:5, and DG 38:0, exhibited relatively higher abundances in CD groups, whereas other species, including DG 36:2 and DG 40:7, displayed higher relative abundances in MeDi groups. Triglyceride species also showed divergent patterns, indicating differential regulation of individual molecular species rather than a uniform response of the entire triglyceride pool. These findings suggest that MeDi-associated changes in cardiac lipid composition extend beyond membrane phospholipids to lipid-storage and glycerolipid metabolic pathways. In addition to diet-associated changes, sphingomyelin species exhibited distinct sex-associated abundance patterns. SM d18:1/18:1 and SM d18:1/26:0 generally displayed higher relative abundances in female than male hearts, particularly under CD conditions, with the difference remaining evident under MeDi. Cholesteryl ester CE 20:5 also demonstrated a distinct dietary pattern, with relatively higher abundance in MeDi groups. The free fatty acid FA 14:0 exhibited comparatively higher abundance in CD-fed hearts. These findings indicate that both dietary treatment and biological sex contribute to heterogeneity in cardiac sphingolipid, sterol ester, and fatty acid composition (**Supplementary Figure S3 C&D**).

Collectively, the ANOVA-ranked lipidomic profiles demonstrate extensive remodeling of cardiac mitochondrial membrane lipids, glycerophospholipids, ether-linked phospholipids, and neutral glycerolipids in response to MeDi, with additional sex-associated differences in selected sphingolipid species. The coordinated changes in cardiolipins and phospholipids are particularly relevant to mitochondrial membrane organization and cardiac lipid homeostasis. However, the coexistence of increased and decreased molecular species within the same lipid classes suggests selective remodeling of lipid composition rather than a generalized change in total lipid abundance.

### Mediterranean diet modulates cardiac fatty acid and acylcarnitine metabolism in a sex-dependent manner

To further investigate the effects of MeDi on cardiac fatty acid metabolism, a focused differential abundance analysis was performed on 47 annotated free fatty acid and acylcarnitine features. In male 5XFAD mice, MeDi significantly altered 20 features compared with CD, including 17 decreased and 3 increased features (**Figure 7B**). Notable reductions were observed in several acylcarnitine species, including CAR 16:0, CAR 18:0, CAR 18:1, CAR 20:0, CAR 14:1, and CAR 12:0, as well as free fatty acids such as FA 18:0 and FA 20:0. Conversely, the monounsaturated fatty acid FA 18:1 and the polyunsaturated fatty acids FA 22:5 and FA 22:6 were increased (**Figure 7C**). In female 5XFAD mice, MeDi significantly altered 15 features, comprising 13 decreased and 2 increased features. Prominent reductions included FA 18:2, FA 18:0, FA 20:4, FA 24:2, FA 14:0, CAR 16:0, CAR 18:0, CAR 18:1, and CAR 20:0, whereas FA 18:1 and CAR 22:0 were increased. The consistent reduction in several medium- and long-chain acylcarnitines in both sexes suggests MeDi-associated remodeling of cardiac fatty acid transport and mitochondrial fatty acid metabolism. These changes may reflect altered fatty acid utilization or oxidation, although direct measurements of mitochondrial fatty acid oxidation would be required to establish changes in metabolic flux. Notably, the increase in FA 18:1 in both sexes, together with increased FA 22:5 and FA 22:6 in males, indicates a shift toward greater relative abundance of selected unsaturated fatty acids, consistent with diet-associated remodeling of cardiac fatty acid composition. Sex-comparison analyses further identified 11 significantly different features under CD (seven higher and four lower in females) and 17 under MeDi (12 higher and five lower in females) (**Figure 7 D&E**). Under MeDi, several medium- and long-chain acylcarnitines, including CAR 10:0, CAR 12:0, CAR 16:0, CAR 18:0, and CAR 20:0, were relatively more abundant in female than male hearts. These findings suggest sex-associated differences in cardiac fatty acid handling and acylcarnitine metabolism following MeDi intervention, potentially reflecting differences in mitochondrial fatty acid utilization, substrate availability, or acylcarnitine turnover between males and females.

Interestingly, MeDi was associated with marked reductions in the glycolysis-associated metabolites pyruvate and lactate in both male and female 5XFAD hearts, accompanied by increased abundances of key TCA cycle intermediates, including citrate and α-ketoglutarate, with increased succinate particularly evident in males (**Figure 5A, and supplementary Figure S2 A&B**). These changes coincided with reductions in several free fatty acids and medium- and long-chain acylcarnitines, suggesting a coordinated remodeling of cardiac energy metabolism that may favor the utilization of fatty acid–derived acetyl-CoA for mitochondrial oxidative metabolism. This metabolic pattern appeared more pronounced in males, suggesting a potentially greater diet-associated shift in cardiac substrate handling. Together, these findings support the possibility that MeDi promotes a metabolic adaptation involving altered glycolytic intermediate availability and mitochondrial substrate utilization in 5XFAD hearts.

### Integrated proteomics, metabolomics, and lipidomics identify coordinated biological responses

Integrated multi-omics analysis revealed extensive MeDi-associated remodeling across protein, metabolite, and lipid abundance profiles. In males, MeDi significantly altered 209 protein features (86 increased and 123 decreased), 67 metabolites (34 increased and 33 decreased), and 445 lipid features (142 increased and 303 decreased). In females, the corresponding changes included 64 proteins (31 increased and 33 decreased), 40 metabolites (19 increased and 21 decreased), and 464 lipid features (198 increased and 266 decreased). Curated functional enrichment highlighted membrane glycerophospholipid/cardiolipin remodeling and neutral lipid TG/DG remodeling as prominent categories in both sexes. In males, 242 of 469 mapped membrane-associated features and 135 of 245 mapped neutral glycerolipid features met the differential abundance criteria. The corresponding numbers in females were 256/469 and 127/245, respectively. Additional categories included sphingolipid/ceramide remodeling, fatty acid oxidation-associated metabolites and proteins, cholesterol/steroid metabolism, mitochondrial respiration-related proteins, central carbon/TCA metabolism, and redox-related pathways. PCA revealed distinct patterns of global molecular variation. The first two principal components explained 57.6% of proteomic variance, 46.2% of metabolomic variance, and 60.7% of lipidomic variance. Lipidomic and metabolomic profiles demonstrated more apparent diet-associated separation than the proteomic dataset. When selected features from all three platforms were integrated across matched samples, PC1 and PC2 explained 48.0% and 13.8% of total variance, respectively, with a prominent separation between CD and MeDi samples. Functional heatmap integration further identified coordinated variation among mitochondrial/peroxisomal lipid-associated proteins, central carbon and amino acid metabolites, cardiolipins, glycerophospholipids, and neutral glycerolipids across the experimental groups.

Collectively, these findings suggest that the cardiac response to MeDi involves interconnected changes in lipid composition, energy-associated metabolism, and protein-level regulatory processes. The convergence of mitochondrial-associated lipid species, fatty acid metabolites, and lipid-handling proteins supports a potential relationship between dietary lipid remodeling and cardiac metabolic adaptation. The different male and female response profiles further suggest that sex may modify the molecular effects of MeDi, although this interpretation requires confirmation from sex × diet interaction statistics and independent functional measurements.

### Integrated multi-omics analysis identifies sex-associated differences in cardiac metabolic and lipid remodeling following Mediterranean diet

To characterize the coordinated cardiac molecular response to MeDi, proteomic, metabolomic, and lipidomic datasets were examined individually and through integrated multi-omics analyses. Among the three omics layers, lipidomics exhibited the greatest number of MeDi-responsive molecular features, followed by proteomics and metabolomics (**Figure 8A**). In male 5XFAD mice, MeDi significantly altered 445 lipid species (142 increased and 303 decreased), 209 proteins (86 increased and 123 decreased), and 67 metabolites (34 increased and 33 decreased) compared with CD. In female mice, MeDi altered 464 lipid species (198 increased and 266 decreased), 64 proteins (31 increased and 33 decreased), and 40 metabolites (19 increased and 21 decreased). Thus, the overall number of significantly altered features was greater in males than females (721 versus 568 across the three omics layers), primarily reflecting more extensive proteomic and metabolomic changes in males. However, females exhibited a slightly greater number of altered lipid species. These findings suggest that the magnitude and composition of MeDi-associated cardiac molecular remodeling differ between sexes.

**Figure 8.**
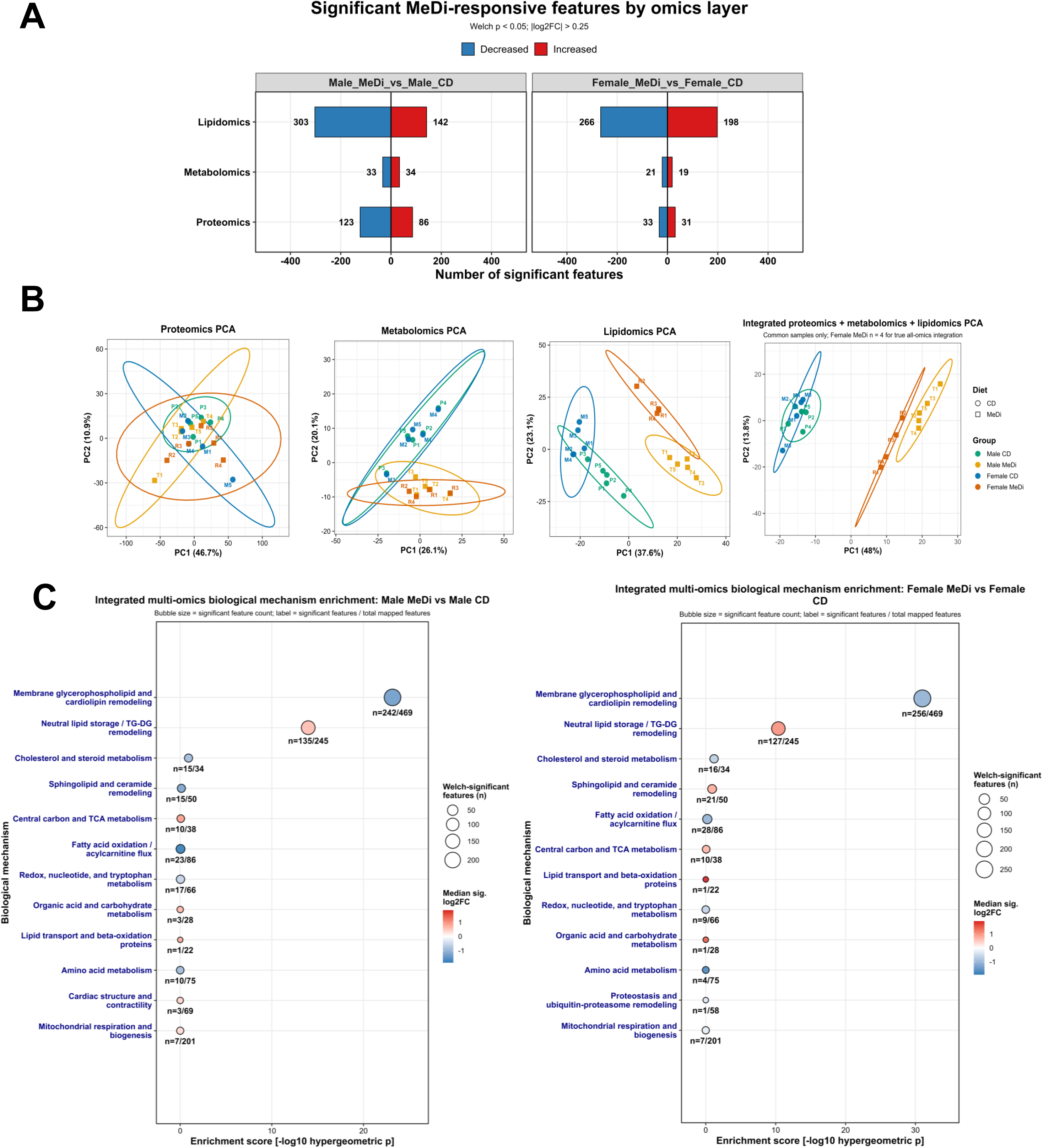
Integrated multi-omics analysis reveals sex-associated differences in cardiac molecular responses to Mediterranean diet in 5XFAD mice. (A) Summary of significantly increased and decreased features across proteomics, metabolomics, and lipidomics in male and female 5XFAD mice receiving MeDi relative to CD. Red and blue indicate increased and decreased feature abundances, respectively. (B) Integrated biological mechanism enrichment in male and female MeDi versus CD comparisons. Bubble size represents the number of significantly altered features, bubble color indicates the median log2FC of significant mapped features, and labels indicate significant features relative to total mapped features within each functional category. Enrichment scores are expressed as −log10(hypergeometric p-value). (C) PCA score plots illustrating sample distributions across proteomics, metabolomics, lipidomics, and integrated multi-omics profiles. Points represent individual mice, colors distinguish experimental groups, and ellipses indicate 95% group-distribution regions. Percentages indicate variance explained by the corresponding principal components.

Of the 469 mapped features associated with this category, 242 were significantly altered in males and 256 in females. The negative median log2 fold changes indicated predominantly decreased abundances of significant membrane glycerophospholipid and cardiolipin species following MeDi. Neutral lipid storage and triacylglycerol–diacylglycerol (TG–DG) remodeling was the second most prominently enriched category, involving 135 of 245 mapped features in males and 127 of 245 in females. In contrast to membrane phospholipids, this category exhibited positive median log2 fold changes, indicating relatively higher abundances of significant TG–DG species following MeDi. These opposing patterns highlight distinct MeDi-associated responses in cardiac membrane lipid composition and neutral glycerolipid metabolism. Additional alterations were identified in cholesterol and steroid metabolism (15/34 features in males and 16/34 in females), with predominantly decreased feature abundances in both sexes. Sphingolipid and ceramide remodeling also differed between groups, involving 15/50 features in males and 21/50 in females, with negative median log2FC in males but positive median log2FC in females. Fatty acid oxidation/acylcarnitine-associated features were significantly altered in both sexes (23/86 in males and 28/86 in females), exhibiting predominantly negative median log2FC. These changes reflect reduced steady-state abundances of several fatty acid and acylcarnitine species suggesting enhanced fatty acid oxidation. Conversely, central carbon and TCA metabolism exhibited positive median log2FC in both sexes (10/38 mapped features each), consistent with the increased abundances of several TCA cycle intermediates identified in the metabolomic analysis. Collectively, these findings suggest coordinated remodeling of cardiac lipid handling, mitochondrial-associated membrane composition, and energy substrate metabolism following MeDi (**Figure 8B**).

To further examine global molecular differences among the four experimental groups, principal component analysis (PCA) was performed for each omics dataset and the integrated multi-omics profiles (**Figure 8C**). Proteomic PCA showed considerable overlap among dietary and sex groups, with the first two principal components explaining 57.6% of the total variance (PC1, 46.7%; PC2, 10.9%). Metabolomic PCA demonstrated clearer separation between CD- and MeDi-fed animals, with PC1 and PC2 explaining 26.1% and 20.1% of the variance, respectively (46.2% combined). Lipidomic PCA revealed more pronounced diet-associated separation along PC1 (37.6%), with additional sex-associated differences along PC2 (23.1%), together explaining 60.7% of the total variance. Integration of proteomic, metabolomic, and lipidomic features from matched samples further enhanced the visualization of diet-associated molecular differences. The integrated PCA explained 61.8% of the total variance across the first two components (PC1, 48.0%; PC2, 13.8%). CD-fed male and female hearts exhibited substantial overlap, whereas MeDi-treated hearts were clearly separated from CD-fed hearts along PC1. Furthermore, male and female MeDi-treated hearts exhibited distinct distributions along PC2, indicating sex-associated differences in the integrated molecular profiles following dietary intervention.

Overall, these findings demonstrate that MeDi is associated with extensive cardiac molecular remodeling in 5XFAD mice, characterized predominantly by changes in membrane glycerophospholipids, cardiolipins, neutral glycerolipids, and fatty acid metabolism-related features. The coordinated alterations in lipid composition and central carbon metabolism suggest potential changes in mitochondrial-associated lipid homeostasis and energy substrate utilization. The distinct male and female molecular response patterns further support the possibility that biological sex influences cardiac metabolic adaptation to Mediterranean diet.

## DISCUSSION

In this study, we demonstrate that long-term MeDi consumption improves subclinical cardiac dysfunction in male and female 5XFAD mice, with distinct sex-dependent structural and molecular responses. MeDi improved myocardial strain in both sexes despite preserved conventional indices of systolic function, while reducing SBP and preventing increased LV mass in males. These functional improvements were accompanied by changes in cardiac metabolism, including enrichment of fatty acid β-oxidation-related proteins, increased TCA intermediates and ATP levels, and extensive lipid remodeling in both sexes. However, males exhibited a broader diet-related response involving mitochondrial organization, respiratory chain assembly, and sarcomeric structural components, along with preservation of myofibrillar integrity and increased mtDNA copy number. In contrast, female 5XFAD hearts maintained myofibrillar structure regardless of diet, with molecular changes predominantly associated with lipid metabolism and lipoprotein transport, while MeDi restored mtDNA copy number. These findings demonstrate improvements in myocardial function in both sexes, accompanied by distinct cardiac structural and metabolic adaptations.

Cardiovascular abnormalities are increasingly recognized as important contributors to AD progression, particularly during the preclinical stage, when shared risk factors such as hypertension, obesity, and dyslipidemia may influence disease development^[37–39]^. Subclinical cardiac dysfunction is associated with cognitive impairment and increased risk of dementia^[40–42]^. More recently, the CABLE study reported that alterations in left heart structure and function, including ventricular hypertrophy and chamber enlargement, were associated with poorer cognitive performance and tau pathology, even among cognitively normal individuals^[43].^ These findings support the importance of identifying early cardiac abnormalities before overt cardiovascular dysfunction develops. In our study, male and female 5XFAD mice exhibited impaired GLS and radial strain despite preserved conventional indices of systolic and diastolic function. The recent American Heart Association scientific statement highlights the value of speckle-tracking echocardiography (STE) for detecting subtle myocardial dysfunction that may not be identified by conventional measures such as EF^[14]^. Despite showing a consistent and comparable physiological range in healthy humans and mice^[44]^, GLS values can vary according to age, sex, and LV loading conditions^[45–47]^. These factors were accounted for in our analyses by matching groups for age and sex and analyzing males and females separately. Although strain measurements can vary according to species, age, sex, and loading conditions, the improvement in GLS and radial strain following MeDi consumption indicates that dietary intervention can attenuate subclinical myocardial dysfunction in this preclinical AD model.

Importantly, our transmission electron microscopy data showed for the first time that the mechanical strain impairments (GLS and GRS) in CD-fed male 5XFAD mice may directly mirror severe cardiomyocyte ultrastructural damage, including myofibrillar disruption and sarcomeric necrosis. In contrast, CD-fed female 5XFAD mice exhibited a significant reduction in GLS despite preserved GRS and myocardial ultrastructure, demonstrating that GLS decline, driven by the high vulnerability of subendocardial fibers to metabolic and oxidative stress, precedes detectable cellular damage in females. The prevention of these deformation deficits following long-term MeDi adherence underscores the translational power of STE not only as an angle-independent biomarker for unmasking hidden cardiometabolic distress, but also as a highly sensitive tool for the early detection of cardiac dyssynchrony and monitoring preventive strategies along the heart-brain axis.

The sex differences observed in myocardial strain were also accompanied by distinct cardiac ultrastructural changes. Transmission electron microscopy revealed severe myofibrillar disruption and cardiomyocyte necrosis in CD-fed male 5XFAD mice, whereas female 5XFAD hearts maintained preserved myofibrillar organization despite alterations in myocardial strain. These findings suggest that impaired myocardial deformation may occur without detectable ultrastructural damage, particularly in females. In males, MeDi prevented the extensive myofibrillar damage observed under the control diet and was associated with the presence of autophagosome-like structures and concentric membranous organelles. Beyond these structural changes, MeDi reduced systolic blood pressure and increased spontaneous locomotor activity in male 5XFAD mice. Interestingly, MeDi also increased heart weight normalized to tibia length (HW/TL), despite preventing the increase in echocardiographic LV mass observed in CD-fed 5XFAD males. In male 5XFAD mice, long-term MeDi adherence significantly reduced systolic blood pressure and boosted spontaneous locomotor activity while inducing an ∼22% increase in total heart weight compared to Wt males fed MeDi. Distinguishing pathological hypertrophy (such as hypertensive heart disease or hypertrophic cardiomyopathy) from physiological or athletic cardiac remodeling represents a diagnostic challenge. A study of male athletes with physiological cardiac hypertrophy^[48]^, considering GLS values < −16% as pathological and ≥ −18% as normal, reported a median GLS of −19% despite mild increases in LV wall thickness and cavity diameter beyond normal reference ranges, showing that GLS supports the differentiation between physiologic and pathologic left ventricular hypertrophy. Other groups also used GLS to distinguish pathologic hypertrophy of male hypertrophic cardiomyopathy patients from LV hypertrophy due to arterial hypertension, in professional athletes with LV hypertrophy and healthy controls^[49]^. In our study, the combination of improved myocardial strain, reduced blood pressure, and preserved myofibrillar structure suggests that the increased HW/TL observed in MeDi-fed males was not accompanied by deterioration in cardiac function. However, additional measurements would be necessary to determine whether these changes represent physiological remodeling. In females, MeDi improved myocardial strain without significant changes in LV mass or blood pressure, indicating that functional improvements occurred in the absence of major structural alterations.

The cardiac benefits of MeDi were accompanied by substantial changes in energy metabolism. The healthy heart relies predominantly on fatty acid oxidation for ATP production while maintaining the metabolic flexibility to utilize glucose, lactate, ketone bodies, and amino acids according to energy demands^[50, 51]^. In contrast, cardiac dysfunction is frequently associated with impaired mitochondrial metabolism and altered substrate utilization, including increased reliance on glycolytic pathways^45^. Our proteomic analysis revealed enrichment of fatty acid β-oxidation and lipid catabolic pathways in both male and female 5XFAD hearts following MeDi consumption. In males, these changes were accompanied by reduced abundance of glycolysis-related proteins and enrichment of mitochondrial respiratory chain organization and complex IV assembly. Consistent with these findings, metabolomic analysis showed reduced cardiac pyruvate and lactate levels, together with increased TCA cycle intermediates, acetyl-CoA, and ATP in both sexes. These changes suggest alterations in myocardial energy substrate utilization, although direct measurements of metabolic flux are required to establish whether MeDi increases fatty acid oxidation or decreases glycolytic activity. Altered glucose metabolism is also a recognized feature of AD, although its patterns vary across tissues and disease stages. Cerebral glucose hypometabolism has been widely reported in AD, while recent studies indicate that restoring glucose metabolism or regulating glycolysis in specific brain cell populations can improve cognitive function and reduce AD-related pathology^[52, 53]^. These findings suggest that AD is characterized by brain cell-specific metabolic inflexibility, with distinct cell populations exhibiting either compensatory glycolytic activation or impaired glucose metabolism, rather than a uniform reduction in cerebral energy metabolism. In addition, a compound able to restore glycolytic function through the activation of phosphoglycerate kinase 1 ameliorates cognitive deficits, Aβ deposition, and Tau hyperphosphorylation in 3×Tg-AD mice model^[54]^. Glycolysis is also the primary pathway through which red blood cells (RBCs) generate ATP, and alterations in RBC metabolism is reported in patients with AD. Notably, the activities of glycolytic and pentose phosphate pathway enzymes, as well as Na⁺/K⁺-ATPase, were significantly lower in RBCs from older adults than in young adult controls, whereas RBCs from patients with AD or non-AD dementias exhibited higher enzyme activities than those from the young adult group^[55]^. Together, these observations support a broader relationship between AD and metabolic dysfunction, although the mechanisms underlying cardiac metabolic changes may differ from those in the brain.

Beyond mitochondrial metabolism, our integrated multi-omics analysis identified lipid metabolism as a major component of the cardiac response to MeDi. Lipidomics revealed the greatest number of altered molecular features among the three omics datasets, with clearer separation by diet and partial separation by sex. Integrated analysis showed changes in membrane glycerophospholipid and cardiolipin remodeling, neutral lipid storage, and triacylglycerol–diacylglycerol metabolism in both sexes. These lipid-related changes were accompanied by distinct non-mitochondrial proteomic profiles. In male 5XFAD hearts, MeDi-associated proteins were enriched in extracellular matrix, cytoskeletal, and sarcomeric components, including the Z disc and I band, consistent with the preserved myofibrillar organization observed by transmission electron microscopy. In contrast, female hearts exhibited changes predominantly associated with lipid and lipoprotein transport compartments, including chylomicrons and high- and low-density lipoprotein particles. These differences indicate that the cardiac molecular response to MeDi involves distinct protein networks in males and females, while sharing broader changes in lipid-related metabolic pathways. The relationship between these lipid alterations and myocardial function requires further investigation, particularly regarding membrane composition, mitochondrial lipid homeostasis, and cardiac energy metabolism. In addition to changes in cardiac energy metabolism, MeDi altered metabolites associated with gut microbial activity. Cardiac levels of propionate and butyrate, two short-chain fatty acids (SCFAs) produced through microbial fermentation of dietary fiber, were increased in MeDi-fed 5XFAD mice. These metabolites have been implicated in the regulation of energy metabolism, glucose homeostasis, and cardiometabolic health ^[56]^. Consistent with their potential metabolic benefits, circulating propionate and butyrate levels is inversely associated with obesity and blood glucose levels in patients with obesity and type 2 diabetes ^[57]^. In 5XFAD mice fed a MeDi, we observed changes in the cardiac bile acid (BA) profile, characterized by increased levels of the secondary BA deoxycholate (DCA) and decreased levels of the primary conjugated BA taurocholate (TChol). BAs are amphipathic molecules that facilitate fat digestion and act as signaling molecules regulating glucose and lipid metabolism and immune homeostasis. Notably, TChol has been associated with gut dysbiosis, whereas DCA is a marker of eubiosis ^[58–60]^. In addition to these changes in microbial metabolites, MeDi reduced cardiac levels of isocitrate, a TCA intermediate metabolite. The clinical relevance of these metabolic changes is supported by findings from Cheng et al.^[61]^. performed plasma metabolomics in a large 20-year follow-up cohort of adults living in the community. They found that lower circulating levels of isocitrate and taurocholate are associated with longevity and ideal cardiovascular health, with lower risk for developing cardiovascular events over the follow-up period and with greater likelihood of achieving longevity free of any cardiovascular disease. Collectively, these findings suggest that MeDi modulated the gut microbiome and its metabolites contributed to the mitigation of cardiac dysfunction and metabolic imbalance in our preclinical AD model.

In conclusion, long-term MeDi consumption improved subclinical myocardial dysfunction in male and female 5XFAD mice, with distinct sex-dependent structural and metabolic responses. In males, these improvements were accompanied by lower systolic blood pressure, prevention of increased LV mass, preservation of myofibrillar integrity, and broader mitochondrial and structural proteomic changes. In females, MeDi improved myocardial strain and restored mtDNA copy number, with molecular changes predominantly associated with lipid metabolism and lipoprotein transport. Across both sexes, integrated multi-omics analyses identified shared changes in cardiac energy and lipid metabolism. These findings support further investigation of dietary interventions as potential strategies to preserve cardiovascular health in the setting of AD-related pathology and highlight the value of myocardial strain imaging for detecting early cardiac dysfunction.

## ACKNOWLEDGMENTS

We thank Dr. Rebecca Solch-Ottaiano for dietary orientation and Trystan St. Louis for technical support with feeding and mouse colony maintenance. We also acknowledge support from the NIH S10 High-End Instrumentation Award (1S10OD032453), which funded the acquisition of the Orbitrap Eclipse Tribrid Mass Spectrometer housed in the Tulane Proteomics Core, and the NIH S10 award (S10OD036410), which funded the acquisition of the Vevo F2 imaging system housed in the Tulane Institute for Integrative Engineering for Health and Medicine.

## Sources of Funding

Research reported in this publication was supported by the National Institutes of Health (P30GM145498). The authors also acknowledge the Tulane Aging COBRE Genomics, Bioinformatics, and Spatial Multiomics Integrated Cores for their contributions to this research.

## DISCLOSURES

Demetrius M. Maraganore and Mariana Acquarone are co-inventors on three patent applications: (1) US Provisional 63/733,817, *“Microbiota Compositions and Methods for Using the Same to Prevent or Treat Cognitive Decline,”* filed December 13, 2024; (2) PCT/US25/59446, *“Microbiota Compositions and Methods for Using the Same to Prevent or Treat Cognitive Decline,”* filed December 12, 2025; and (3) US Provisional 64/050,863, *“Memory, Microbiota, Metabolites: Analysis of Cognitive Health Through Dietary Patterns and Historical Narratives,”* filed April 27, 2026. These patents are exclusively optioned for licensing to CogniBiome Therapeutics, Inc. Dr. Maraganore is the Founder, Chief Executive Officer, and President of the company and Dr. Acquarone is the Co-Founder and Scientific Director of CogniBiome Therapeutics, Inc.

## AUTHOR CONTRIBUTIONS

M.A. and D.M. conceived and designed the research; M.A., B.V., A.L., P.D., F.D., and A.N.M. performed experiments; M.A., B.V., A.L., P.D., and A.K.N.A. analyzed data; M.A., B.V., G.T., S.H.L., G.B., P.D., N.J.H., and D.M. interpreted experiment results; M.A., B.V., P.D., and A.L. prepared figures; M.A. drafted the manuscript; all authors approved the final version of the manuscript.

## Supplemental Material

**Supplementary Figure S1.**
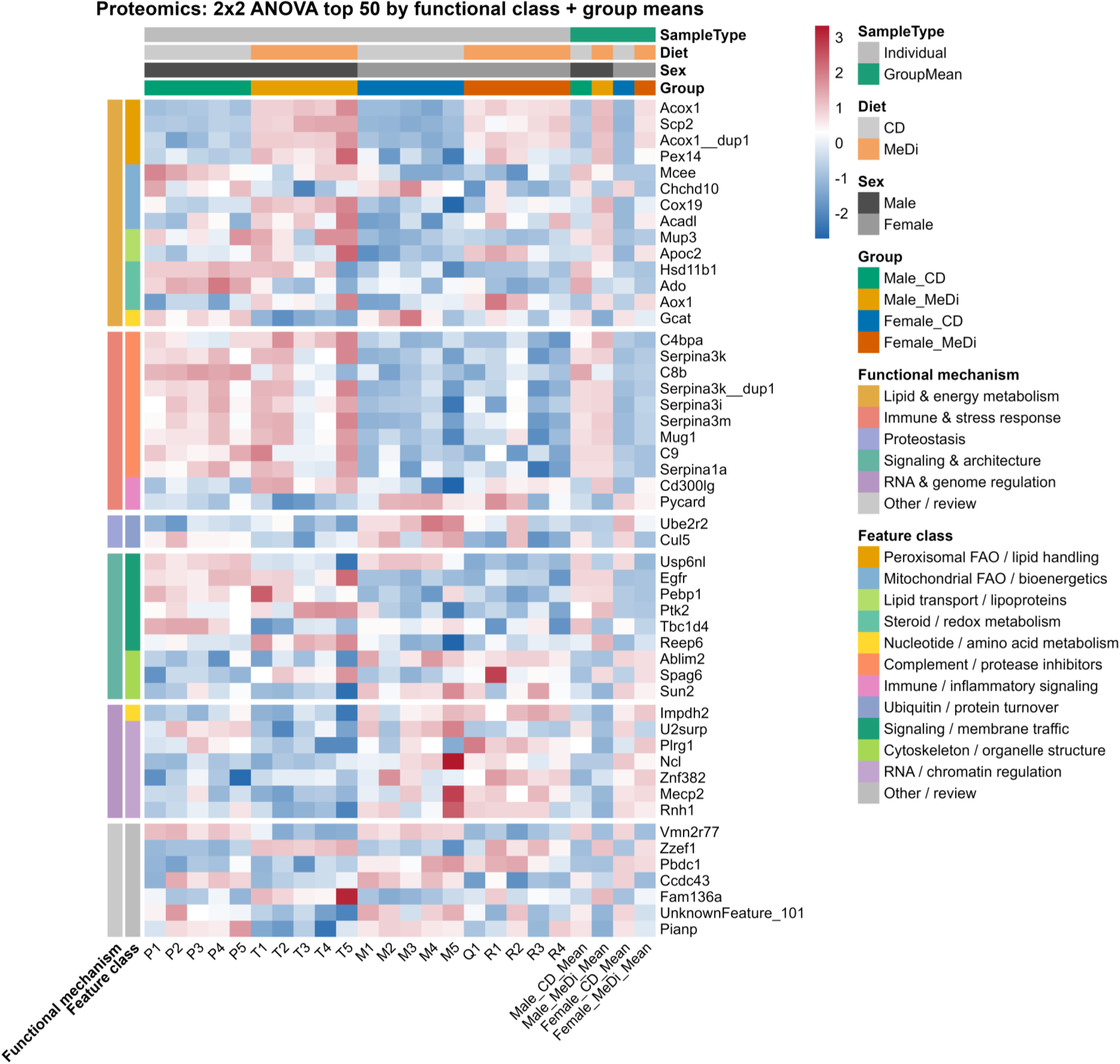
Functional classification of cardiac proteins identified by two-way factorial ANOVA. Heatmap displaying the top 50 ANOVA-ranked proteins across male and female 5XFAD mice maintained on CD or MeDi. Proteins were categorized according to biological functions, including mitochondrial and peroxisomal metabolism, lipid transport, immune and stress responses, proteostasis, cellular signaling, and structural regulation. Individual protein abundances and corresponding experimental group means are represented as row-wise Z-scores. Red and blue indicate relatively higher and lower abundance, respectively. Annotation bars identify sample type, diet, sex, experimental group, protein functional class, and biological mechanism.

**Supplementary Figure S2.**
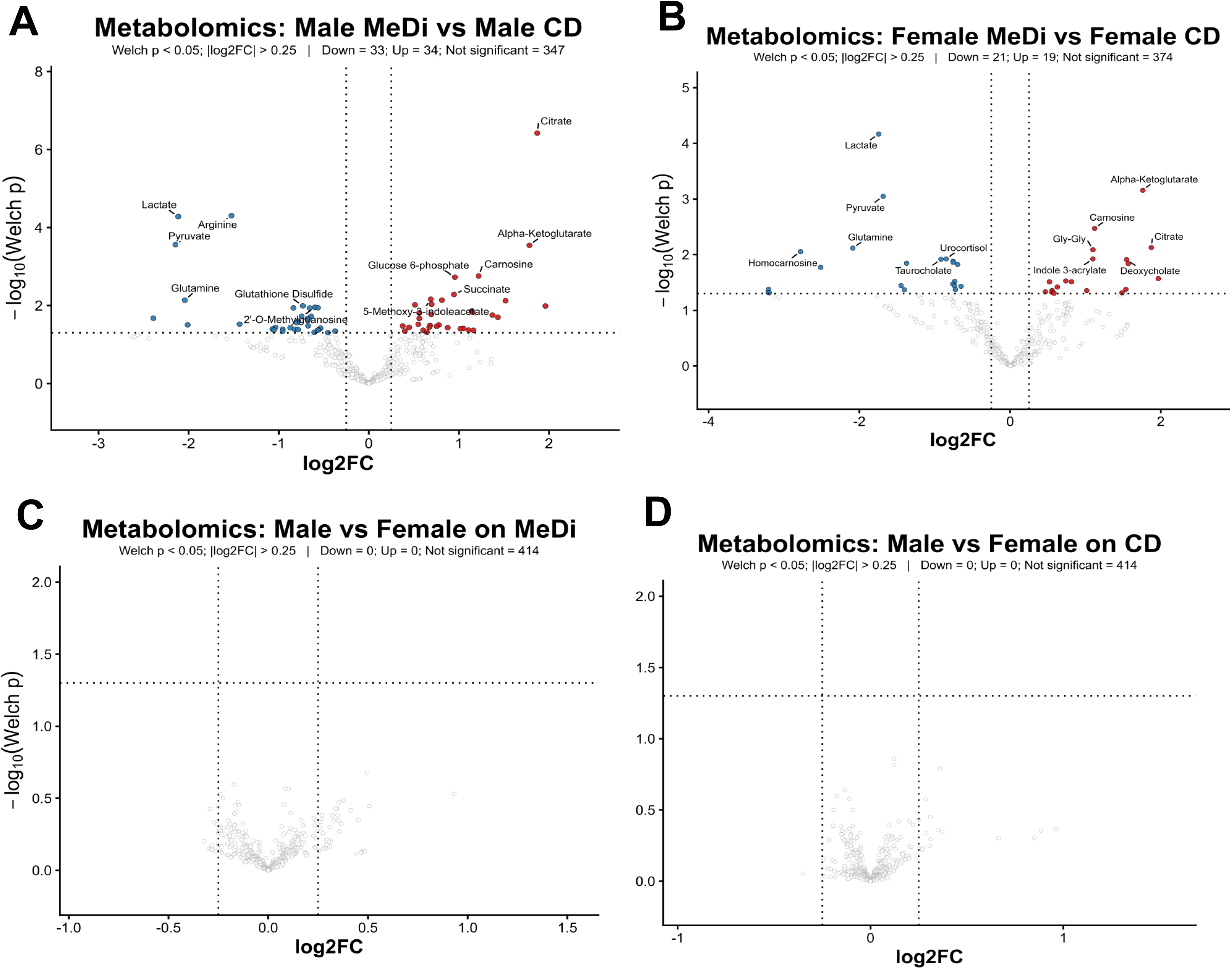
Differential cardiac metabolite abundance across dietary and sex comparisons in 5XFAD mice. Volcano plots illustrating differential metabolite abundance in (A) male MeDi versus male CD, (B) female MeDi versus female CD, (C) male versus female under MeDi, and (D) male versus female under CD. Log2FC is plotted against −log10(raw Welch p-value). Significantly increased and decreased metabolites are highlighted in red and blue, respectively, whereas nonsignificant metabolites are shown in gray. Selected differentially abundant metabolites are annotated. Positive log2FC indicates higher abundance in the first group of each comparison.

**Supplementary Figure S3.**
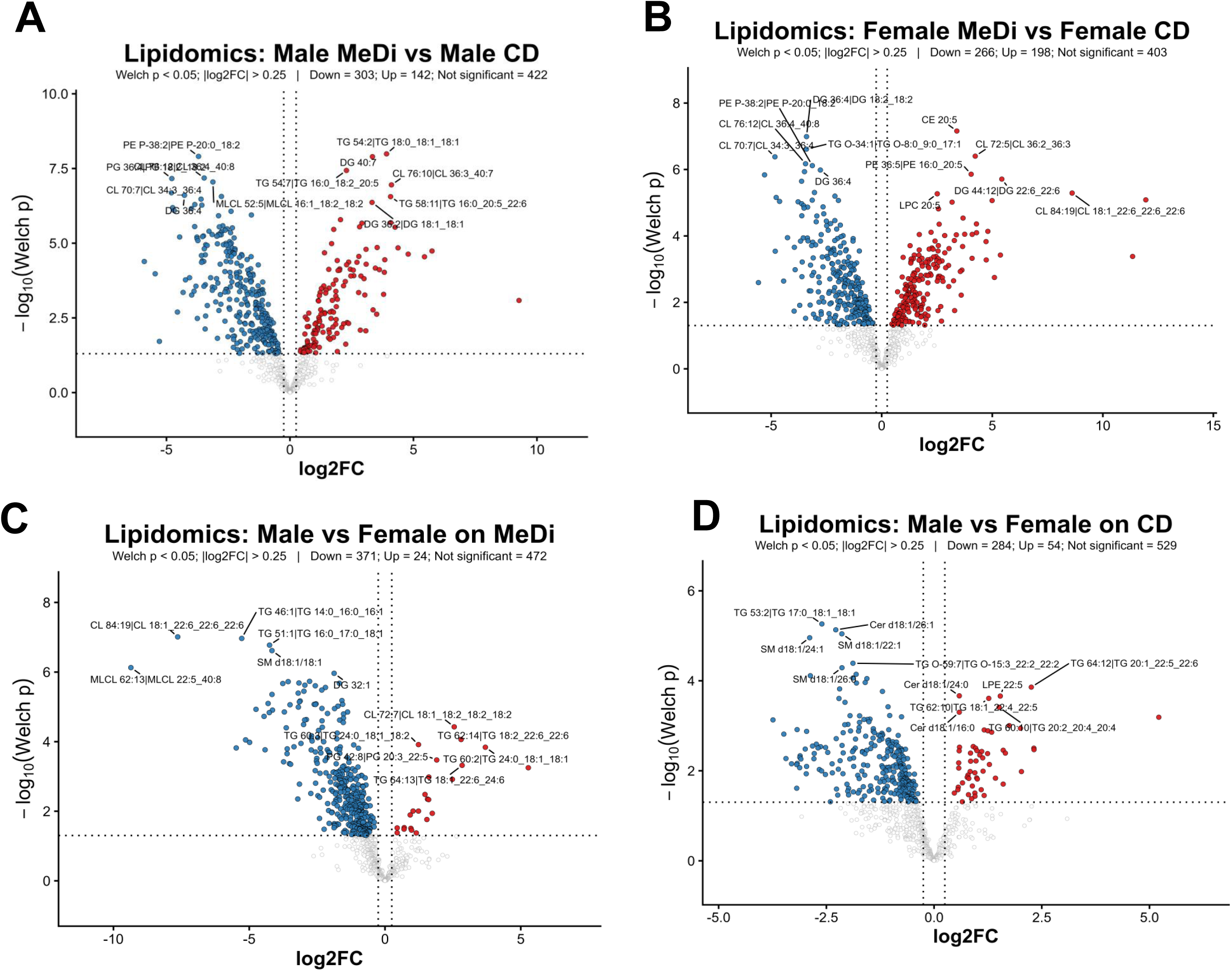
Differential cardiac lipid abundance across dietary and sex comparisons in 5XFAD mice. Volcano plots illustrating lipidomic alterations in (A) male MeDi versus male CD, (B) female MeDi versus female CD, (C) male versus female under MeDi, and (D) male versus female under CD. Log2FC is plotted against −log10(raw Welch p-value). Significantly increased and decreased lipid species are highlighted in red and blue, respectively, whereas nonsignificant features are displayed in gray. Selected lipid species are annotated. Positive log2FC indicates higher abundance in the first group of each comparison.

## Non-standard Abbreviations and Acronyms

5XFAD: Familiar Alzheimer’s Disease
Aβ: Amyloid beta peptide
AD: Alzheimer’s Disease
BA: Bile acid
CD: Control diet
CVD: Cardiovascular disease
DCA: Deoxycholate
EF: Ejection fraction
FAO: Fatty acid oxidation
FS: Fractional shortening
GLS: Global longitudinal strain
LV: Left ventricle
LVAWd: Left ventricle anterior wall thickness at end diastole
MeDi: Mediterranean diet
PCA: Principal component analysis
RLS: Radial longitudinal strain
SBP: Systolic blood pressure
SCFA: Short-chain fatty acid
STE: Speckle-tracking echocardiography
TCA: Tricarboxylic acid cycle
TChol: Taurocholate
Wt: Wild type

## Notes

### Competing Interest Statement

The authors have declared no competing interest.

