## Supplementary Materials for "Mediterranean Diet Prevents Alzheimer’s-Related Cardiac Dysfunction by Modulating Heart Lipid Metabolism in a Sex-Specific Manner"

**Short title**: Cardioprotective Effects of the Mediterranean Diet in AD

Mariana Acquarone^1#^, Bruna Visniauskas^2^, Pragney Deme^2^, Ana Leite^2^**,** Alejandra N. Martinez^3^, Allan K.N. Alencar^4^**,** Fabiola Diniz^5^, Giovane Tortelote^5^, Sarah H. Lindsey^2^, Gregory Bix^3^, Norman J. Haughey^2^, Demetrius Maraganore^1^.

^1^Department of Neurology, Tulane University School of Medicine, New Orleans, LA, USA.

^2^ Department of Pharmacology, Tulane University School of Medicine, New Orleans, LA, USA.

^3^Department of Translational Neuroscience, Tulane University School of Medicine, New Orleans, USA.

^4^Department of Biomedical Engineering, Tulane University, New Orleans, LA, USA

^5^Department of Pediatrics, Tulane University School of Medicine, New Orleans, LA, USA.

**Corresponding Author:** Mariana Acquarone, Department of Neurology, Tulane School of Medicine, macquarone@tulane.edu

**Methods**

***Animals***

All mice were obtained from Jackson Laboratory and maintained in the Tulane University vivarium. All animals were housed in a controlled vivarium at 22°C with a 12:12 h light-dark cycle (lights on at 6:00 AM and off at 6:00 PM). All procedures in the present study complied with the NIH Guide for the Care and Use of Laboratory Animals and were approved by the Tulane University Animal Care and Use Committee. Animals had unlimited access to water and were fed a standard chow diet until control (CD) or Mediterranean (MeDi) diets were introduced (Table 1S).

***Body composition by dual-energy X-ray absorptiometry***

Body composition and bone mineral content (BMC) were evaluated using dual-energy X-ray absorptiometry (DEXA; InAlyzer2 System, Model S, Micro Photonics Inc.). Measurements were performed using X-ray energies of 80 and 45 kV at 0.85 mA in a fan-beam configuration. Mice were anesthetized with isoflurane (5% for induction and 1.5–2.5% for maintenance) during the 84-second scan. Dual-energy X-rays were used to obtain high-resolution images for accurate quantification of body composition and bone mass.

***Strain imaging and analysis based on speckle tracking***

The acquisition of cardiac images was conducted as previously described^[1]^ using a Vevo F2 Imaging System (Visual Sonics, Toronto, Canada) equipped with a 20 MHz ultra-high-frequency linear-array transducer. The imaging procedure was executed by a trained investigator who remained unbiased regarding the group allocation. Initially, mice were positioned in a supine posture on an electric heating pad, ensuring the body temperature was maintained at 37 °C by continuously monitoring their rectal temperature. Anesthesia was induced using a 3% isoflurane/oxygen mixture. To ensure stable heart rates, the isoflurane concentration was gradually reduced to a minimum of 1-2% during the examination. Depilatory cream was applied to remove hair from the ventral thorax and EKG monitoring was conducted throughout the procedure using limb electrodes. Additionally, pre-warmed ultrasound gel was applied to minimize any cold stimulation experienced by small animals. The transducer was adjusted to obtain parasternal long-axis images. After obtaining the long-axis images, the probe was rotated by 90° to capture short-axis images at the level of the mid-papillary muscles. Speckle tracking technology was used to measure global longitudinal and radial strain on B-mode images to detect subclinical cardiac dysfunction. For the analyses of longitudinal and radial strain parameters, B-mode videos in the parasternal long-axis view were used. Only B-mode images with a frame rate exceeding 200 frames per second were considered for these analyses. The speckle tracking-based strain analyses were performed offline using the VevoStrain software (Visual Sonics, Toronto, Canada). To minimize variability, three consecutive cardiac cycles between two respiration cycles were selected for each strain analysis. The endocardial and epicardial borders were traced semi-automatically by placing multiple tracking points. The speckle tracking-based strain recording allowed the evaluation of strains specific to six myocardial segments per LV view. A negative value indicated fiber shortening, occurring in the longitudinal dimensions, while a positive value demonstrated fiber thickening in the radial dimension^[2]^. The automated strain analysis software provided heart rates.

***Conventional echocardiographic imaging and analysis***

LV structural parameters, such as wall thickness and diameter, were measured using M-mode at the mid-papillary muscle level in the short-axis view. Measurements were averaged over five consecutive cardiac cycles. Relative wall thickness was calculated by the formula (2×PWd)/LVEDD.

***Intra- and interobserver reproducibility***

To assess both echocardiographic intra- and interobserver variability, we randomly selected 20 images. These images were blindly analyzed twice at 1-month intervals by one trained observer and independently analyzed by a second trained observer.

**Proteomics by Liquid chromatography–tandem mass spectrometry (LC-MS/MS)**

Peptide samples were analyzed using a Thermo Fisher Orbitrap Eclipse Tribrid mass spectrometer coupled to a Vanquish Neo LC system. Chromatographic separation was performed using a trap-and-load configuration with a PepMap Neo C18 trap column (5 µm, 300 µm × 5 mm) and an EASY-Spray PepMap Neo separation column (75 µm × 500 mm, 1500 bar). Samples were analyzed using a chromatographic gradient of 5-30% acetonitrile in 0.1% formic acid over 90 minutes, followed by 30 - 95% over 35 minutes. The gradient was maintained at 95% for 15 minutes, decreased to 5% for 8 minutes, and re-equilibrated at 2%. The flow rate was 0.3 µL/min. Full MS scans were acquired in the Orbitrap at a resolution of 120,000 over a mass range of 375–1500 m/z. Data-independent acquisition (DIA) consisted of one full MS scan followed by 41 MS/MS isolation windows per cycle, with an approximately 3-second cycle time. Higher-energy collisional dissociation (HCD) was performed at a normalized collision energy of 30%. MS/MS spectra were acquired at a resolution of 30,000 over a mass range of 350–950 m/z, using a 15 m/z isolation window. Raw MS/MS data were analyzed using Spectronaut 20.3 (Biognosys) with the directDIA Pulsar search workflow against the reviewed Mus musculus Swiss-Prot protein database (TaxID: 10090; version October 1, 2025). Carbamidomethylation of cysteine (+57.021 Da) was specified as a fixed modification, while protein N-terminal acetylation (+42.011 Da) and methionine oxidation (+15.995 Da) were included as variable modifications. Trypsin/P digestion was specified, allowing up to two missed cleavages and peptide lengths of 7–52 amino acids. A false discovery rate (FDR) below 1% was applied for peptide identification. Missing abundance values were estimated using a global imputation strategy based on protein abundance information across biological replicates. Protein abundance data were exported for statistical analysis.

***Metabolomics and Lipidomics***

Lipids and polar metabolites were extracted from heart tissue homogenates using a modified Matyash extraction method to generate separate lipid-rich (upper organic) and metabolite-rich (lower aqueous) fractions for downstream lipidomic and metabolomic analyses^[3].^. Briefly, 490 µL of heart tissue homogenate was diluted with 510 µL of deionized water in glass tubes, followed by the addition of 2 mL of methanol:methyl tert-butyl ether (MTBE) (1:3, v/v) containing a mixture of isotopically labeled internal standards. The lipid internal standard mixture included phospholipids (PC 12:0/12:0, PS 12:0/12:0, PE 12:0/12:0, PG 12:0/12:0, PA 12:0/12:0, and PI 12:0/12:0), cholesteryl ester (cholesteryl-d7 palmitate), sphingolipids (Cer d18:1/12:0 and SM d18:1/12:0), glycerolipids (DG d5-(16:0/16:0) and TG d5-(16:0/18:0/16:0)), and glycosphingolipids (GalCer d18:1/12:0, GlcCer C12, and LacCer d18:1/12:0), all purchased from Avanti Polar Lipids (Alabaster, AL, USA). Metabolite internal standards included glucose-13C6, glucose-6-phosphate-13C6, hexanoic acid-d11, lauric acid-d23, chenodeoxycholic acid-d5, glutamic acid-d3, citric acid-d4, lauroylcarnitine-d3, hexanoylcarnitine-d3, 25-hydroxycholesterol-d6, Cytidine-5,6-d2, tyrosine-d2, valine-d5, tryptophan-d5, and caffeine-d3, all purchased from LGC Standards (Manchester, NH, USA). These internal standards were selected to represent structurally diverse classes of lipids and metabolites and were used to monitor extraction efficiency, assess instrument performance, and normalize analyte responses for technical variability. Samples were vortex-mixed and incubated on ice for 30 min, followed by centrifugation at 3,500 × g for 10 min at 4°C to achieve phase separation. The upper organic layer and lower aqueous layer were collected separately and stored at −20°C until analysis.

***Lipidomics Analysis***

Lipidomic profiling was performed using a SCIEX 7600 ZenoTOF mass spectrometer (SCIEX, Redwood City, CA, USA) coupled to an Exion UPLC system equipped with a binary pump, autosampler, degasser, and thermostatted column compartment. Prior to LC-MS/MS analysis, 1 mL of the organic extract was evaporated under a gentle stream of nitrogen (Organomation Associates Inc., Berlin, MA, USA) and reconstituted in 150 µL of dichloromethane:methanol (1:1, v/v) containing 5 mM ammonium acetate. Chromatographic separation was achieved using a Phenomenex Luna Polar C18 column (100 × 2.1 mm, 2.6 µm, 100 Å) maintained at 55°C. The autosampler temperature was set at 12°C, and 10 µL of sample was injected. Lipids were separated using a binary gradient consisting of mobile phase A (20% isopropanol, 30% acetonitrile, and 50% water containing 1 mM ammonium acetate) and mobile phase B (90% isopropanol, 9% acetonitrile, and 1% water containing 10 mM ammonium acetate). The gradient program was as follows: 0 min, 10% B; 2.7 min, 45% B; 2.8 min, 53% B; 9.0 min, 65% B; 9.1 min, 89% B; 11.0 min, 92% B; 11.1 min, 100% B; 15.1 min, 100% B; 16.0 min, 10% B; and 18.0 min, 10% B, for a total run time of 18 min. The 7600 ZenoTOF system was equipped with an Optiflow Turbo V™ ion source operating in electrospray ionization (ESI) mode. Data were acquired in separate positive, and negative ionization runs using data-independent acquisition (DIA). Instrument calibration was performed automatically every five injections using the calibrant delivery system (CDS) and a standard ESI calibration solution. TOF-MS spectra were acquired with an accumulation time of 250 ms, while MS/MS spectra were collected using a collision energy of 35 V and an accumulation time of 50 ms. For information-dependent acquisition (IDA), the top 10 precursor ions were selected with dynamic background subtraction (DBS) enabled and a mass tolerance of 50 mDa. Source parameters were set as follows: ion source gas 1 (GS1), 35 psi; ion source gas 2 (GS2), 30 psi; curtain gas, 35 psi; and source temperature, 250°C. Raw lipidomic data were processed using MS-DIAL software (version 5.1) for peak detection, lipid identification, alignment, and annotation based on accurate mass, retention time, and MS/MS spectral matching^[4]^.

***Metabolomics Analysis***

For metabolomic analysis, 1 mL of the aqueous fraction containing metabolites and internal standards was completely dried using a vacuum concentrator (Thermo Scientific Savant SpeedVac SPD120P2, Waltham, MA, USA). Dried extracts were reconstituted in 120 µL of ice-cold 50% methanol containing 0.1% formic acid, vortexed thoroughly, and centrifuged at 13,000 rpm for 10 min at 4°C. The resulting supernatants were transferred to LC-MS vials for analysis. Targeted semi-quantitative metabolomic profiling paired with automated untargeted structural validation was performed using a SCIEX QTRAP 6500+ triple quadrupole-linear ion trap mass spectrometer equipped with an IonDrive Turbo V electrospray ionization source. Data were acquired using scheduled multiple reaction monitoring (MRM) with information-dependent acquisition (IDA) operated separately in both positive and negative ion modes at +5.0 kV and −4.5 kV, respectively. Source parameters were optimized as follows: curtain gas, 35 psi; source temperature, 450°C; ion source gas 1 (GS1), 35 psi; and ion source gas 2 (GS2), 45 psi; collision-activated dissociation (CAD) gas was set to 11, and dwell time is 10 ms. Hybrid targeted/untargeted data acquisition was driven by an Information Dependent Acquisition (IDA) criteria level linked over a primary survey experiment. The survey scan targeted 600 small molecule metabolites using the Scheduled Multiple Reaction Monitoring (sMRM) algorithm. The sMRM detection window was set to 45 seconds for each compound with an optimized target scan time of 0.25 seconds, yielding an average individual ion accumulation/dwell time of 5–20 ms per transition. The mass spectrometer dynamically triggered an untargeted Enhanced Product Ion (EPI) trap scan whenever an sMRM transition exceeded an intensity threshold of 1,000 counts per second (cps). Dynamic Background Subtraction (DBS) was activated to prevent redundant triggering on matrix background signals. The dependent EPI linear ion trap scan parameters were set as follows: mass range, m/z 50–1,000 Da; scan rate, 10,000 Da/s; and dynamic fill time (DFT) enabled to optimize ion trapping efficiency and eliminate space-charge effects. Fragmentation in the collision cell was achieved using a fixed collision energy (CE) of 35 V paired with a collision energy spread (CES) of 15 V to generate comprehensive, information-rich MS/MS fragment spectra for structural library matching. Data processing and peak integration were carried out using SCIEX OS Software V 5.0.

**Quality Control and Data Normalization**

Lipid and metabolite identifications were validated using pooled quality control (QC) samples analyzed sequentially (n = 5). Lipids and metabolites were retained for downstream analysis only if they were consistently detected in at least four of five QC injections and exhibited a coefficient of variation (CV) below 20%. For lipidomic and metabolomic analyses, analyte abundances were normalized to their respective class-specific internal standards and are reported as analyte-to-internal standard peak area ratios. This normalization strategy minimizes technical variability arising from extraction efficiency, sample processing, and instrument performance. For proteomics, a global imputation strategy was used to more accurately predict abundances that were too low to be directly identified by using an averaging algorithm using the replicate-identified abundances labeled during condition setup (n = 5). Potential significant candidates and abundances were exported in Excel. The data analyzed was filtered by p-values (≤0.05), fold change (≤0.5, ≥2.0), unique peptides (≥2.0), and average log2 values (≥0.25) to further narrow the most significant identified proteins between the analyzed groups.

***Statistical analysis***

Statistical analyses were performed using GraphPad Prism version 11. Sample sizes were determined from an a priori power analysis performed in G*Power Software (Heinrich-Heine-Universität, Dusseldorf, Germany). All data are shown as means ± SEM, with “n” representing the number of individual experiments. For blood pressure, open field, echocardiography and DXA a minimum of 10 mice per group was assessed. For all Omics studies, we used 5 mice per group. Two-way repeated-measures ANOVA was used to assess the main effects of sex, genotype, diet and their interaction. Data are presented as mean ± SEM. Statistical significance was set at P<0.05.

**Supplementary Tables**

**Table 1S. Composition of Experimental Diets**

| **Category** | **Component** | **Control Diet D17031601** | **Mediterranean Diet D12052702G** | **Unit** |
| --- | --- | --- | --- | --- |
| **Ingredient composition** | Casein | 200 | 44 | g |
|  | Fish protein isolate | 0 | 27 | g |
|  | Egg white | 0 | 9 | g |
|  | Beef, cooked, powdered | 0 | 61.9 | g |
|  | L-Cystine | 3 | 3 | g |
|  | Corn starch | 491 | 0 | g |
|  | Maltodextrin | 140 | 0 | g |
|  | Wheat starch | 0 | 365 | g |
|  | Potato starch | 0 | 0 | g |
|  | Sucrose | 0 | 61 | g |
|  | Fructose | 0 | 19 | g |
|  | Cellulose, BW200 | 75 | 40.7 | g |
|  | Inulin | 25 | 13.5 | g |
|  | Corn oil | 0 | 0 | g |
|  | Soybean Oil | 70 | 0 | g |
|  | Menhaden oil (200 ppm tBHQ) | 0 | 13.2 | g |
|  | Palm kernel oil | 0 | 9.9 | g |
|  | Butter, anhydrous | 0 | 7.4 | g |
|  | Flaxseed oil | 0 | 6.1 | g |
|  | Olive oil | 0 | 117.7 | g |
|  | tert-butylhydroquinone | 0.0049 | 0.0023 | g |
|  | Mineral mix S10026 | 10 | 10 | g |
|  | Dicalcium phosphate | 13 | 13 | g |
|  | Calcium carbonate | 5.5 | 5.5 | g |
|  | Potassium citrate, 1 H2O | 16.5 | 16.5 | g |
|  | Vitamin mix V10001 | 10 | 10 | g |
|  | Biotin (1%) | 0 | 0.014 | g |
|  | Choline bitartrate | 2 | 2 | g |
|  | Cholesterol | 0 | 0 | g |
|  | Resveratrol (100% trans-resveratrol) | 0 | 0.0225 | g |
|  | FD&C Red Dye #40 | 0.04 | 0.05 | g |
|  | FD&C Yellow Dye #5 | 0 | 0 | g |
|  | FD&C Blue Dye #1 | 0.01 | 0 | g |
|  | **Total** | **1061.0549** | **855.4888** | **g** |
| **Proximate composition** | Protein | 177.0 | 112.6 | g |
|  | Carbohydrate | 570.5 | 416.7 | g |
|  | Fat | 72.4 | 175.2 | g |
|  | Cholesterol | 0.0 | 0.07 | g |
|  | Fiber | 93.8 | 50.8 | g |
| **Composition (g%)** | Protein | 16.7 | 13.2 | % |
|  | Carbohydrate | 53.8 | 48.7 | % |
|  | Fat | 6.8 | 20.5 | % |
|  | Cholesterol | 0.0 | 0.009 | % |
|  | Fiber | 8.8 | 5.9 | % |
| **Energy contribution** | Protein | 708 | 450 | kcal |
|  | Carbohydrate | 2282 | 1667 | kcal |
|  | Fat | 652 | 1577 | kcal |
|  | **Total** | **3642** | **3694** | **kcal** |
| **Energy distribution** | Protein | 19 | 12 | kcal % |
|  | Carbohydrate | 63 | 45 | kcal % |
|  | Fat | 18 | 43 | kcal % |
| **Contribution to Protein** | Casein | 98.3 | 34.0 | g% |
|  | Fish Protein Isolate | 0.0 | 22.8 | g% |
|  | Egg White | 0.0 | 6.5 | g% |
|  | L-Cystine | 1.7 | 2.7 | g% |
| **Contribution to Carb** | Corn Starch | 76.6 | 0.0 | g% |
|  | Wheat Starch | 0.0 | 80.1 | g% |
|  | Maltodextrin | 23.4 | 0.0 | g% |
|  | Sucrose | 0.0 | 15.1 | g% |
|  | Fructose | 0.0 | 4.7 | g% |
| **Fatty acid and related composition** | Saturated fatty acids (SFA) | 0.0 | 32.3 | g |
|  | Monounsaturated fatty acids (MUFA) | 0.0 | 92.8 | g |
|  | Polyunsaturated fatty acids (PUFA) | 0.0 | 26.4 | g |
|  | Total n-6 | 0.0 | 17.1 | g |
|  | Total n-3 | 0.0 | 8.5 | g |
|  | 12+14+16 | 0.0 | 26.3 | g |
|  | Oleic acid | 0.0 | 88.5 | g |
|  | Linoleic acid | 0.0 | 16.9 | g |
|  | Cholesterol | 0.0 | 0.1 | g |
|  | Fiber | 0.0 | 50.8 | g |
|  | SFA | 0.0 | 3.8 | g% |
|  | MUFA | 0.0 | 10.8 | g% |
|  | PUFA | 0.0 | 3.1 | g% |
|  | Total n-6 | 0.0 | 2.0 | g% |
|  | Total n-3 | 0.0 | 1.0 | g% |
|  | 12+14+16 | 0.0 | 3.1 | g% |
|  | Oleic acid | 0.0 | 10.3 | g% |
|  | Linoleic acid | 0.0 | 2.0 | g% |
|  | Cholesterol | 0.0 | 0.0 | g% |
|  | Fiber | 0.0 | 5.9 | g% |
|  | SFA | 0.0 | 7.9 | kcal % |
|  | MUFA | 0.0 | 22.6 | kcal % |
|  | PUFA | 0.0 | 6.4 | kcal % |
|  | Total n-6 | 0.0 | 4.2 | kcal % |
|  | Total n-3 | 0.0 | 2.1 | kcal % |
|  | 12+14+16 | 0.0 | 6.4 | kcal % |
|  | Oleic acid | 0.0 | 21.6 | kcal % |
|  | Linoleic acid | 0.0 | 4.1 | kcal % |
|  | n-6/n-3 ratio | 0.0 | 2.0 | ratio |

**Table 2S. Echocardiographic and morphometric parameters in male and female Wt and 5XFAD mice fed a CD or MeDi**

| **Parameter** | **Wt ♀**  **CD** | **Wt ♂**  **CD** | **Wt ♀**  **MeDi** | **Wt ♂**  **MeDi** | **5XFAD ♀ CD** | **5XFAD ♂ CD** | **5XFAD ♀ MeDi** | **5XFAD ♂ MeDi** |
| --- | --- | --- | --- | --- | --- | --- | --- | --- |
| Heart Rate (bpm) | 518 ± 8 | 499 ± 11 | 491 ± 12 | 493 ± 15 | 497 ± 15 | 517 ± 17 | 471 ± 11 | 502 ± 10 |
| LV diameter; s (mm) | 1.9 ± 0.08 | 2.2 ± 0.14 | 1.8 ± 0.17 | 2.2 ± 0.15 | 1.5 ± 0.18 | 2 ± 0.15 | 1.9 ± 0.1 | 2.2 ± 0.14 |
| LV Diameter; d (mm) | 3.3 ± 0.06 | 3.6 ± 0.17 | 3.1 ± 0.18 | 3.6 ± 0.1 | 2.9 ± 0.18 | 3.4 ± 0.13 | 3.3 ± 0.08 | 3.7 ± 0.09 |
| LV Volume; s (µL) | 11.9 ± 1.3 | 16.7 ± 2.4 | 10.7 ± 2.4 | 16.7 ± 2.9 | 7.5 ± 2.1 | 13.9 ± 1.9 | 12.2 ± 1.4 | 16.8 ± 2.9 |
| LV Volume; d (µL) | 45.5 ± 2 | 54.9 ± 5.6 | 40.9 ± 5 | 53.6 ± 3.5 | 33.6 ± 5 | 48.8 ± 4.2 | 45.7 ± 2.5 | 57.9 ± 3.3 |
| LV Stroke Volume (µL) | 33.7 ± 1.4 | 38.3 ± 3.6 | 30.2 ± 3.1 | 36.9 ± 1.3 | 26.1 ± 3.1 | 34.9 ± 3.1 | 33.5 ± 1.5 | 41.2 ± 1.6 |
| LV Ejection Fraction (%) | 74.2 ± 2.1 | 70.9 ± 2.2 | 76.4 ± 3.1 | 70.6 ± 3.4 | 80.4 ± 3.1 | 72.4 ± 3.5 | 74.1 ± 2.2 | 72.6 ± 3.1 |
| LV Fractional Shortening (%) | 42.5 ± 2 | 39.7 ± 1.7 | 44.8 ± 2.8 | 40 ± 2.7 | 49.1 ± 3.6 | 41.8 ± 3.6 | 42.7 ± 2.3 | 41.8 ± 2.5 |
| LV Cardiac Output (mL/min) | 17.4 ± 0.7 | 20 ± 1.2 | 14.6 ± 1.4 | 18.1 ± 0.7 | 12.9 ± 1.4 | 17.8 ± 1.2 | 15.7 ± 0.6 | 20.7 ± 0.9 |
| LV Mass (mm) | 93.6 ± 7 | 107 ± 6.6 | 88.8 ± 9.3 | 109 ± 4 | 81.9 ± 8.4 | 158 ± 10.5 | 86.8 ± 5.2 | 129 ± 8.1 |
| LVAW; d (mm) | 1 ± 0.06 | 0.99 ± 0.04 | 0.91 ± 0.05 | 0.99 ± 0.05 | 1.1 ± 0.06 | 1.2 ± 0.07 | 0.94 ± 0.04 | 1 ± 0.02 |
| LVPW; d (mm) | 0.9 ± 0.08 | 1 ± 0.12 | 1 ± 0.09 | 1.1 ± 0.12 | 0.9 ± 0.09 | 1.3 ± 0.13 | 0.9 ± 0.05 | 1.2 ± 0.07 |
| FBW (g) | 24.2 ± 0.3 | 30.7 ± 0.4 | 30 ± 1.6 | 41.1 ± 1.4 | 22.5 ± 0.6 | 29.4 ± 0.6 | 24.2 ± 0.3 | 30.7 ± 0.4 |
| Heart wt./tibia (mg/mm) | 0.006 ± 0.0001 | 0.008 ± 0.0002 | 0.006 ± 0.0002 | 0.009 ± 0.0002 | 0.00 ± 0.0001 | 0.009 ± 0.0003 | 0.005 ± 0.0001 | 0.011 ± 0.0003 |
| BMD, g/cm^2^ | 0.067 ± 0.001 | 0.068 ± 0.002 | 0.073 ± 0.001* | 0.072 ± 0.001* | 0.072 ± 0.001 | 0.070 ± 0.001 | 0.077 ± 0.001* | 0.074 ± 0.001* |

**Notes:** Data is presented as mean ± SEM. Statistical analysis was performed using two-way ANOVA followed by Tukey’s multiple comparisons test, with significance set at (p < 0.05). FBW, final body weight; HW, heart weight; LVAW, left ventricular anterior wall; LVPW, left ventricular posterior wall; BMD, Bone Mineral Density. * vs Control diet
